# Progesterone receptor expression drives transcriptional maturation of hiPSC-derived cardiac models

**DOI:** 10.64898/2026.12.24.776605

**Authors:** Francesca Butera, Jessica L. Hall, Elizabeth Stout, Ryan F. Leung, Alexander Maytum, Jerico Revote, Pooja Venkat, Stephanie R. Hyslop, Ellen B. Keen, James W. McNamara, Elizabeth S. Ng, Andrew G. Elefanty, Alejandro Hidalgo, Jose M. Polo, James E. Hudson, Kevin I. Watt, David A. Elliott, Enzo R. Porrello

## Abstract

The utility of human induced pluripotent stem cell (hiPSC) derived cardiomyocytes as a model system is restrained by transcriptional immaturity even in the most advanced 3D culture systems. Previously, we identified upregulation of the progesterone receptor (PGR) transcription factor as a hallmark of adult cardiomyocyte maturation in humans. Here, we tested whether *PGR* expression enhances the maturity of hiPSC-cardiac models. *PGR* expression in hiPSC-cardiac organoids upregulated genes associated with muscle development and repressed cell cycle genes, consistent with a more mature postnatal transcriptional program. Profiling genomic occupancy revealed that PGR primarily acts at enhancer regions distal to transcriptional start sites, including 238 cardiac-specific genes not found in PGR-dependent regulatory programs in other cell types. Furthermore, we identify BCL6 as a transcriptional target of *PGR* and demonstrate that BCL6 partially mediates PGR transcriptional repression of non-myocyte gene programs. Overall, we show that PGR rewires the transcriptome of hiPSC-cardiac models towards a more mature postnatal phenotype.

## INTRODUCTION

The ability to produce cardiac cells from human induced pluripotent stem cells (hiPSCs) has transformed our capacity to model human biology, understand disease mechanisms, screen therapeutic interventions and directly replace cells lost to disease (Mummery et al., 2012). However, hiPSC-derived cells are immature and typically resemble fetal rather than adult cells, which limits their utility in these contexts (Pocock et al., 2025). Protocols to differentiate cardiac cells from hiPSCs have evolved significantly in the last decade to improve maturation by incorporating hormone stimulation (Parikh et al., 2017), metabolic substrate switching (Mills et al., 2017; Yang et al., 2019; Feyen et al., 2020; Tu et al., 2026), multicellularity (Giacomelli et al., 2020; Landau et al., 2024; Voges et al., 2023a), electrical pacing (Nunes et al., 2013; Shen et al., 2022), mechanical loading (Tulloch et al., 2011) and small molecule-mediated induction of metabolic signalling pathways (Pocock et al., 2025). However, despite improvements in physiological maturation of hiPSC-derived cardiomyocytes, the consensus in the field is that hiPSC-derived cardiac cells remain fetal– or neonatal-like in terms of transcriptional profile and cell cycle activity (Pocock et al., 2025). Therefore, rewiring hiPSC-derived cardiomyocytes towards a more mature adult-like cell identity remains a goal in the field.

Previously, we identified that the motif for the progesterone receptor (PR/PGR), a transcription factor and steroid hormone receptor responsive to the natural progesterone (PG) ligand (Evans, 1988), is enriched in open chromatin regions in adult but not fetal cardiomyocytes (Sim et al., 2021). Furthermore, *PGR* gene expression in humans is upregulated postnatally in female and male cardiomyocytes, whereas its expression in hiPSC-derived cardiomyocytes remains low to undetectable (Sim et al., 2021). These results suggest that PGR may have important functions during postnatal cardiac development in humans that extend beyond its known roles in female reproductive biology (Kumar and Magon, 2012). Importantly, PGR has the same DNA binding motif as the glucocorticoid receptor (Strähle et al., 1989), which is known to play a critical role during postnatal cardiomyocyte maturation (Pianca et al., 2022; Da Pra et al., 2026), suggesting that these receptors could share physiological functions. However, it is unclear whether the PGR gene regulatory program can be harnessed to transcriptionally mature hiPSC-derived cardiomyocytes. Furthermore, while the binding targets of PGR are well characterised in ovarian and breast cells, PGR target genes in cardiomyocytes are unknown and cannot be inferred since PGR has highly cell type-specific DNA binding patterns (Clarke and Graham, 2012; Yin et al., 2012; Dinh et al., 2019; Dotts et al., 2023; Montague Redecke et al., 2025). Human systems are crucial for understanding the role of PGR in cardiac development, since *Pgr* is not expressed in the adult mouse heart and genetic deletion of *Pgr* has no effect on the murine cardiac transcriptome (Sim et al., 2021).

Here, we took advantage of the low baseline *PGR* expression in hiPSC-cardiac models to define PGR-induced transcriptional programs and genome-wide DNA binding patterns. Using this gain-of-function system, we show that PGR shifts gene expression in hiPSC-cardiac monolayers and 3D organoids towards a more mature cardiomyocyte transcriptional signature, upregulating genes associated with muscle development while downregulating cell cycle genes. Mechanistically, this occurs through PGR binding to genomic regions that are typically distal to the transcriptional start site of PGR-upregulated genes, with preferential binding to intronic and intergenic regions. In addition, PGR upregulates expression of the transcription factors *BCL6*, *KLF15*, and *ZBTB16*, which are expressed in adult cardiomyocytes in the human heart. siRNA knockdown studies revealed that 10.5 % of PGR-downregulated genes were dependent on *BCL6* expression. These studies suggest that BCL6 mediates PGR-induced reinforcement of cardiomyocyte identity through repression of non-myocyte lineages. In summary, our data show that PGR can be harnessed to further enhance the maturation of hiPSC-derived cardiomyocytes by rewiring the transcriptome towards an adult-like state.

## RESULTS

### PGR expression in hiPSC-cardiac organoids drives transcriptional changes associated with muscle development and cell cycle exit

To investigate the role of PGR in cardiomyocytes, we generated hiPSC-cardiac monolayers from a female (PB5.1) and a male (PB10.5) hiPSC line derived from healthy donors (Vlahos et al., 2019). Quantification of *PGR* mRNA in PB5.1 hiPSC-cardiac monolayers at baseline revealed low to undetectable expression, thus providing a PGR-naïve system to investigate the effects of PGR addition (**Figure 1A and 1B**). Initially, *PGR* overexpression was induced by transduction of adeno-associated virus serotype 6 (AAV6) using empty AAV6 as a control (**Figure 1B**). Based on the expression level of *PGR* and the canonical PGR target *FKBP5*, the optimal MOI was 1.21 x 10^5^, which was subsequently used for this study (**Figure 1B**). In addition, we generated an AAV6-*PGR-Halo*, which expresses a Halo-tagged PGR fusion protein that allows both classification of PGR positive (PGR+) cells based on thresholding of single cell quantification of Halo intensity (**Figure S1A**) and the nuclear translocation of PGR post-addition of progesterone (PG) (**Figure 1C,D** and **Figure S1A-E**). Quantification of nuclear PGR intensity in hiPSC-derived cardiac monolayers indicated that PGR nuclear localisation was negligible when cells were cultured from differentiation Day 15-20 in PG-free conditions (i.e. B27 minus PG based media), while media containing PG, either B27 or exogenously added PG at 10 μM, resulted in high nuclear PGR (**Figure 1C-D, Figure S1B**). Quantification of nuclear PGR intensity relative to the ring/perinuclear (cytoplasmic) region and total PGR (nuclear plus ring region PGR) indicated that increases in nuclear PGR with PG resulted from an increase in total PGR as well as PGR translocation from the cytoplasm to the nucleus (**Figure S1C-F**). Hereon, experiments were performed with hiPSC-cardiac cells cultured with B27 including progesterone (10 µM).

**Figure 1:**
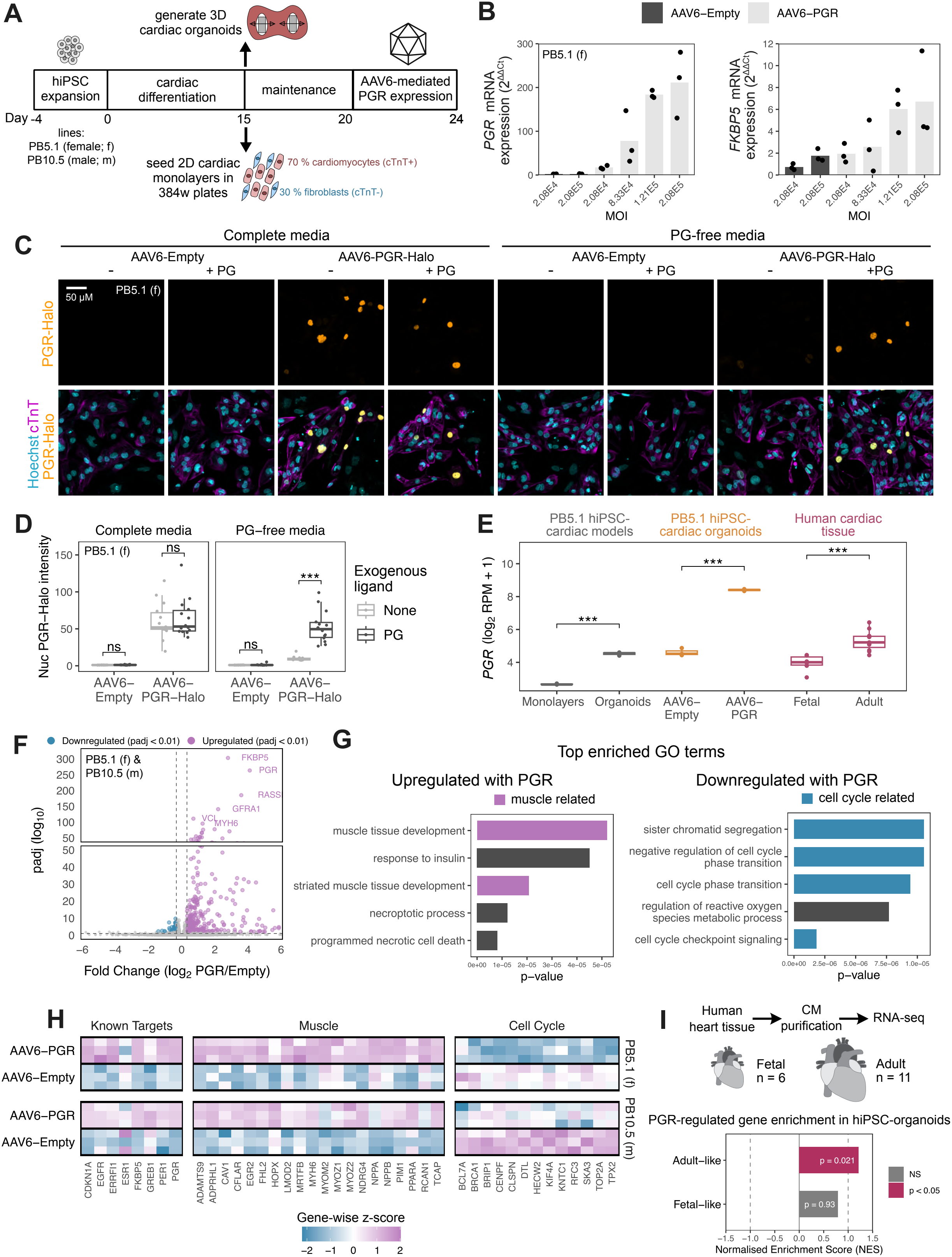
PGR expression transcriptionally rewires hiPSC-cardiac models to downregulate the cell cycle and upregulate muscle-related processes. (A) Protocol for generation of hiPSC-cardiac models. hiPSCs are seeded 4 days prior to 15-day cardiac differentiation, as described in Voges et al., (2023), at which point cells are harvested and seeded into cardiac organoids or as cardiac monolayers. Cardiac models are maintained for five days prior to 96 hr AAV6 transduction, after which cells are harvested for genomic analysis or fixed for immunofluorescence. (B) RT-qPCR analysis of PGR and FKBP5 (prototypical PGR target) expression normalised to a GAPDH control. HiPSC-cardiac monolayers were transduced with AAV6-PGR (MOI 2.08 x 104, 8.33 x 104, 1.21 x 105, 2.08 x 105) or AAV6-Empty with the lowest and highest MOI as controls (2.08 x 104 and 2.08 x 105). The MOI 1.21 x 105 was selected for experiments hereafter. 3 technical replicates were performed per condition. (C) Representative images of PB5.1 cardiac monolayers maintained and transduced in complete or PG-free media with or without exogenous PG addition (10 μM). (D) Nuclear PGR-Halo intensity quantified using the Halo ligand in cardiac monolayers derived from PB5.1 (female) hiPSCs (data from PB10.5 male hiPSCs in Figure S1). Monolayers were transduced with AAV6-PGR-Halo or AAV6-Empty for 96 hr at MOI 1.21 x 105. Cardiac monolayers were maintained from day 15 to day 20 in complete media or progesterone (PG)-free media, with or without exogenous PG added (10 μM). Transduction was performed in the same PG conditions as maintenance. Points represent individual wells from 3 biological replicates. Boxplots show the median and interquartile range. Statistical tests were performed within each media and AAV condition, with PG addition compared to no exogenous PG ligand by two-sided Welch’s two sample t-test and Benjamini-Hochberg multiple test correction. NS: p > 0.05. ns (non-significant) =p >0.05, * p< 0.05, ** p <0.01, *** p <0.001. (E) RNA-seq quantification of PGR mRNA abundance (reads per million; RPM) from bulk RNA-seq in 1) hiPSC-cardiac monolayers and organoids in baseline conditions; 2) PB5.1 hiPSC-cardiac organoids following AAV6-transduction (96 hr at MOI 1.21 x 105); and 3) purified cardiomyocytes from human heart tissue developmentally stratified (dataset originally from Sim et al., 2021). (F) Volcano plot of genes showing statistical significance against fold change of gene expression for AAV6-PGR compared to AAV6-Empty treatment, calculated using DESeq2. Upregulated genes (higher with AAV6-PGR treatment) are purple and downregulated genes (lower with AAV6-PGR treatment) are blue. Statistically significant genes were thresholded at padj < 0.01 and llog2FCl > 0.32 (25 % absolute fold change). (G) Over-representation analysis (ORA) for Gene Ontology (GO) biological processes for statistically significant (padj < 0.01) genes identified by RNA-seq differential expression analysis of AAV6-PGR versus AAV6-empty treatment. Significantly downregulated (log2 fold change < –0.32) and upregulated (log2 fold change > 0.32) genes were analysed independently. The top 5 upregulated and top 5 downregulated pathways are shown. (H) mRNA abundance from RNA-seq of known PGR target genes (based on literature) and genes and associated with the muscle and cell cycle-related GO terms from (G). Statistically significant differentially expressed genes for comparison between AAV6-PGR and AAV6-Empty are shown (llog2 fold changel > 0.32, padj < 0.01). Data are z-score normalised per gene. (I) Gene set enrichment analysis of PGR-regulated genes identified by RNA-seq analysis of hiPSC-cardiac organoids transduced with AAV6-PGR for adult versus fetal cardiac gene sets from human cardiac tissue (Sim et al., 2021). A normalised enrichment score (NES) > 1 indicates positive enrichment.

Having established a system to induce PGR expression with nuclear localisation in hiPSC-cardiac cells, we performed bulk RNA-seq following 96 hr AAV transduction to assess the transcriptional effects of *PGR* overexpression in hiPSC-cardiac organoids, using untransduced hiPSC-cardiac organoids and PB5.1 cardiac monolayers as controls (Mills et al., 2017; Voges et al., 2023a; Pocock et al., 2025). In the untransduced models, we noted upregulation of *PGR* expression at baseline from monolayers to organoids, with hiPSC-cardiac organoids expressing a *PGR* level similar to cardiomyocytes in the fetal human heart and below the *PGR* level in the adult human heart (**Figure 1E**; in vivo data from (Sim et al., 2021). Transduction with AAV6-PGR significantly increased *PGR* gene expression in both female (PB5.1) and male (PB10.5) cardiac organoids (**Figure 1E and Figure S1G**). Principal component analysis (PCA) separated samples primarily by cell line and then by treatment, with some overlap between AAV6-Empty and untransduced cells (CTRL) (**Figure S1H**). Differential expression analysis revealed 439 genes significantly altered by AAV6-PGR (log_2_FC over AAV-Empty > 0.32 equivalent to an absolute fold change > 25 %; padj < 0.01) (**Figure 1F**). AAV6-PGR expression upregulated 371 genes (85 %), including *PGR* and *FKBP5*, which were the most upregulated genes by statistical significance (**Figure 1F**). Over-representation analysis of PGR-upregulated genes revealed multiple biological pathways associated with muscle development (**Figure 1G**), in line with our previous finding that PGR is associated with cardiac muscle maturation (Sim et al., 2021). For the 68 genes downregulated by PGR, 4 of the 5 top over-represented pathways were cell cycle-related, including checkpoint signalling and chromosome segregation, suggesting that PGR negatively regulates cell cycle progression (**Figure 1G**).

Prototypical PGR targets (*EGFR*, *ERRFI1, ESR1*, *FKBP5* and *PGR*) and muscle related genes showed similar expression in hiPSC-cardiac organoids derived from PB5.1 (female) versus PB10.5 cells (male) at basal levels and a similar degree of up-regulation with AAV6-PGR transduction (**Figure 1H**). The muscle-related PGR-regulated genes included several encoding components of the sarcomere, including the M-band protein Myomesin 2 (*MYOM2*), Titin-cap (*TCAP*), and Myosin Heavy Chain 6 (*MYH6*). We previously reported upregulation of *MYH6* in the adult compared to fetal human heart, although it is less dominant than the related gene *MYH7* (Sim et al., 2021). In comparison, we identified a subset of PGR-repressed cell cycle genes more highly expressed in PB10.5-cardiac organoids compared to PB5.1-cardiac organoids under basal conditions (**Figure 1H**). This subset included the proliferation marker *TOP2A*, which facilitates chromosome segregation prior to cell division (Swan et al., 2020), which was downregulated with PGR expression in both hiPSC lines (**Figure 1H**). We also identified PGR upregulation of the CDK inhibitor *CDKN1A* (p21), which prevents the G1 to S transition (Barr et al., 2017) and is an established PGR target in breast cells (Owen et al., 1998), suggesting that PGR expression may suppress cell cycle activity in cardiac cells.

Having previously performed transcriptional profiling of fetal and adult human hearts using RNA-seq of purified cardiomyocytes (Sim et al., 2021), we sought to compare the transcriptional changes caused by PGR expression in hiPSC-cardiac organoids to transcriptional changes observed in the human heart with postnatal maturation (**Figure 1I**). Gene set enrichment analysis using the Sim et al. (2021) human heart RNA-seq datasets revealed that PGR-regulated genes were enriched for adult-like genes in the human heart (p = 0.021) but not fetal-like genes (p = 0.93). These data suggest that PGR expression shifts the transcriptome of hiPSC-cardiac organoids towards an adult-like cardiac gene signature.

### AAV6-mediated PGR expression causes cell cycle exit of hiPSC-cardiomyocytes

Cell cycle activation in cardiomyocytes following AAV-mediated PGR expression was assessed using immunofluorescence staining of phospho-RB (pRB) and Ki67, which both mark cells that have proceeded past the G1/S cell cycle checkpoint (Chellappan et al., 1991; Gerdes et al., 1991) (**Figure 2**). RB binds to E2F transcription factors and prevents E2F activation of cell cycle genes, while cell cycle progression is enabled by RB phosphorylation by CDKs, which facilitates release of RB from E2F proteins (Chellappan et al., 1991). Ki67 has a role in both interphase and mitosis and is only expressed in cells during cell cycle progression. To visualise cardiomyocytes, a cardiomyocyte reporter line expressing an Actinin2::mScarlet3 fusion protein from the *ACTN2* locus (*ACTN2^mScarlet3/+^*) was used to generate cardiac organoids (**Figure 2A**). AAV6-PGR (96 hr transduction) led to a significant reduction of the percentage of cardiomyocytes (ACTN2+ve) positive for nuclear Ki67 (**Figure 2B**) or pRB (**Figure 2C**). To check whether PGR expression affects the distribution of hiPSC-cardiac subpopulations, we analysed ACTN2 expression with AAV6-Empty and AAV6-PGR and found no change in cardiomyocyte percentage between conditions, showing that PGR expression does not affect the proportion of cardiomyocytes (**Figure S2**).

**Figure 2:**
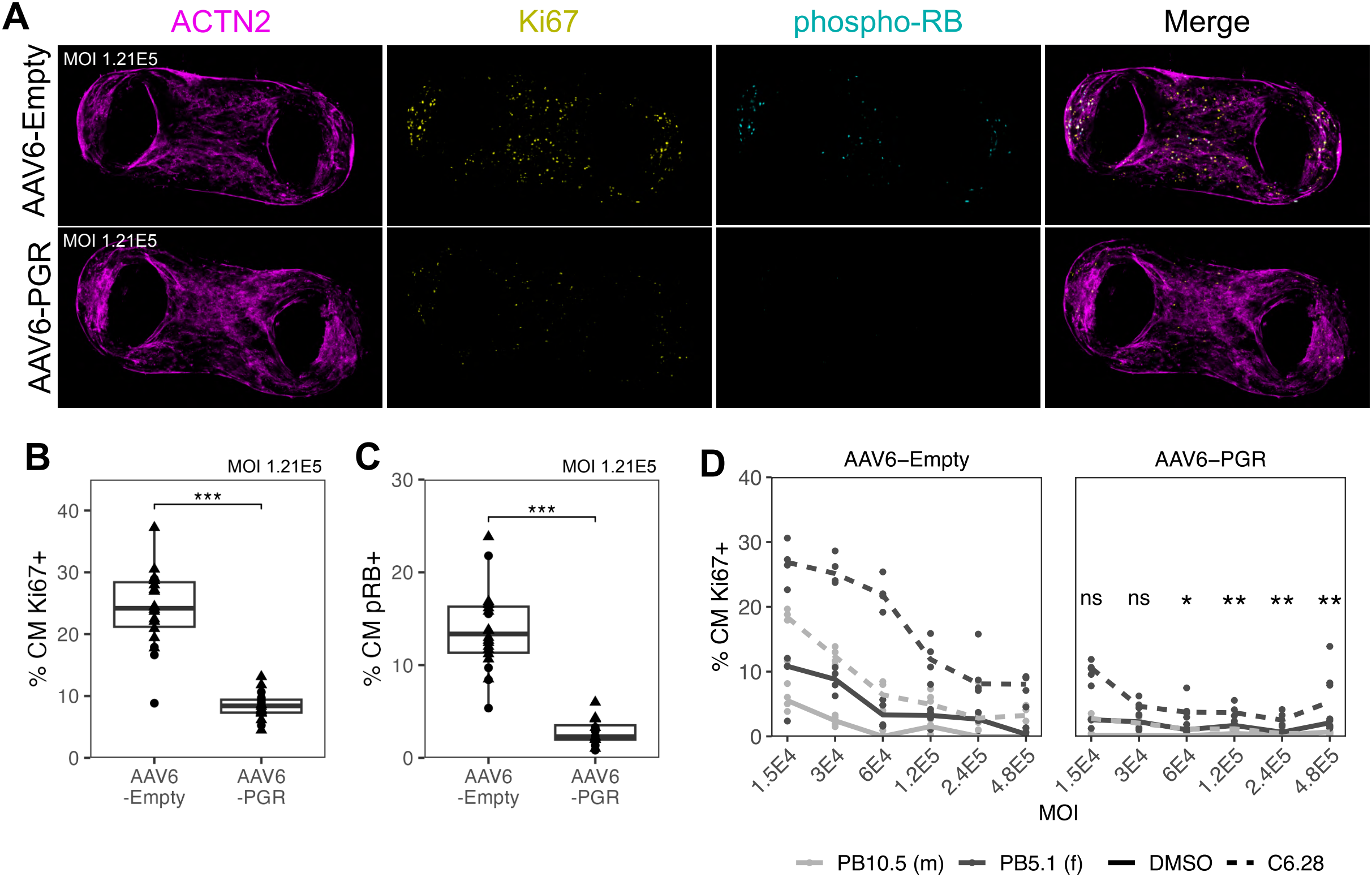
PGR expression reduces cell cycle activity in hiPSC-cardiac models. (A) Representative images of hiPSC-cardiac organoids expressing ACTN2-mScarlet and stained for Ki67 and phospho-RB (pRB) with 96 hr transduction with AAV6-Empty or AAV6-PGR (MOI 1.21 x 105). (B-C) Quantification of percentage of cardiomyocytes (ACTN2+ cells) in hiPSC-cardiac organoids positive for (B) Ki67 or (C) pRB. Data are shown for technical replicates (wells) from 3 biological repeats. AAV6-PGR was compared with AAV6-Empty using a two-sided Welch’s t-test. *** p <0.001. (D) Quantification of the percentage of cardiomyocytes (cTnT+ cells) positive for Ki67. HiPSC-cardiac monolayers were transduced with AAV6-Empty or AAV6-PGR at an MOI range for 96 hr including 48 hr treatment with DMSO or the mitogen C6.28 (3 μM). Statistical labels indicate whether effect of C6.28, compared to DMSO, differs between AAV6-PGR and AAV6-Empty for each MOI using interaction contrasts from a binomial GLMM (AAV6 x drug x MOI with cell line as a co-variate). Statistical results are Benjamini-Hochberg-adjusted. NS: p > 0.05. ns (non-significant) = p > 0.05, * p < 0.05, ** p < 0.01, *** p < 0.001. Line colour indicates hiPSC line and line-type indicates 48 hr compound treatment (solid = DMSO; dashed = C6.28 at 3 μM).

Next, we tested whether PGR expression inhibits the mitogenic effect of Compound 6.28 (C6.28), a potent pro-proliferative small molecule inhibitor of MST1/GSK3 previously identified through high-throughput screening of hiPSC-cardiac organoids (Mills et al., 2017). PGR expression reduced the percentage of Ki67+ cardiomyocytes in response to C6.28 (48 hr treatment; **Figure 2D**), demonstrating that PGR prevents cell cycle re-entry in response to a potent cardiomyocyte mitogen.

### PGR preferentially binds to regions distal to the transcriptional start site to increase gene expression

To identify the primary genomic targets of PGR in cardiac cells, we assayed the loci directly bound by PGR using CUT&RUN in hiPSC-cardiac monolayers transduced with AAV6-PGR or AAV6-Empty as a control (**Figure 3A**). CUT&RUN was performed with an anti-PGR antibody that showed the expected nuclear PGR localisation by immunofluorescence in cells following AAV6-PGR-Halo transduction (**Figure 3A**) and high correlation with the Halo-ligand (R^2^ = 0.9, **Figure S3A**). AAV6-PGR samples were highly correlated for detected CUT&RUN peaks and clustered distinctly from AAV6-Empty samples (**Figure S3B**). 10,767 genomic regions, assigned to 6,951 genes using HOMER nearest-gene annotation, were identified post-filtering against background peaks present in samples transduced with AAV6-Empty. Peaks with a PGR motif within 400 bp of the summit were filtered for, resulting in 1,264 regions with high confidence PGR binding, corresponding to 939 genes (**Figure 3A and 3B**). Of the 939 PGR-bound genes, 74 genes (7.9 %) were differentially regulated by PGR expression according to RNA-seq in hiPSC-cardiac organoids (**Figure 1**).

**Figure 3:**
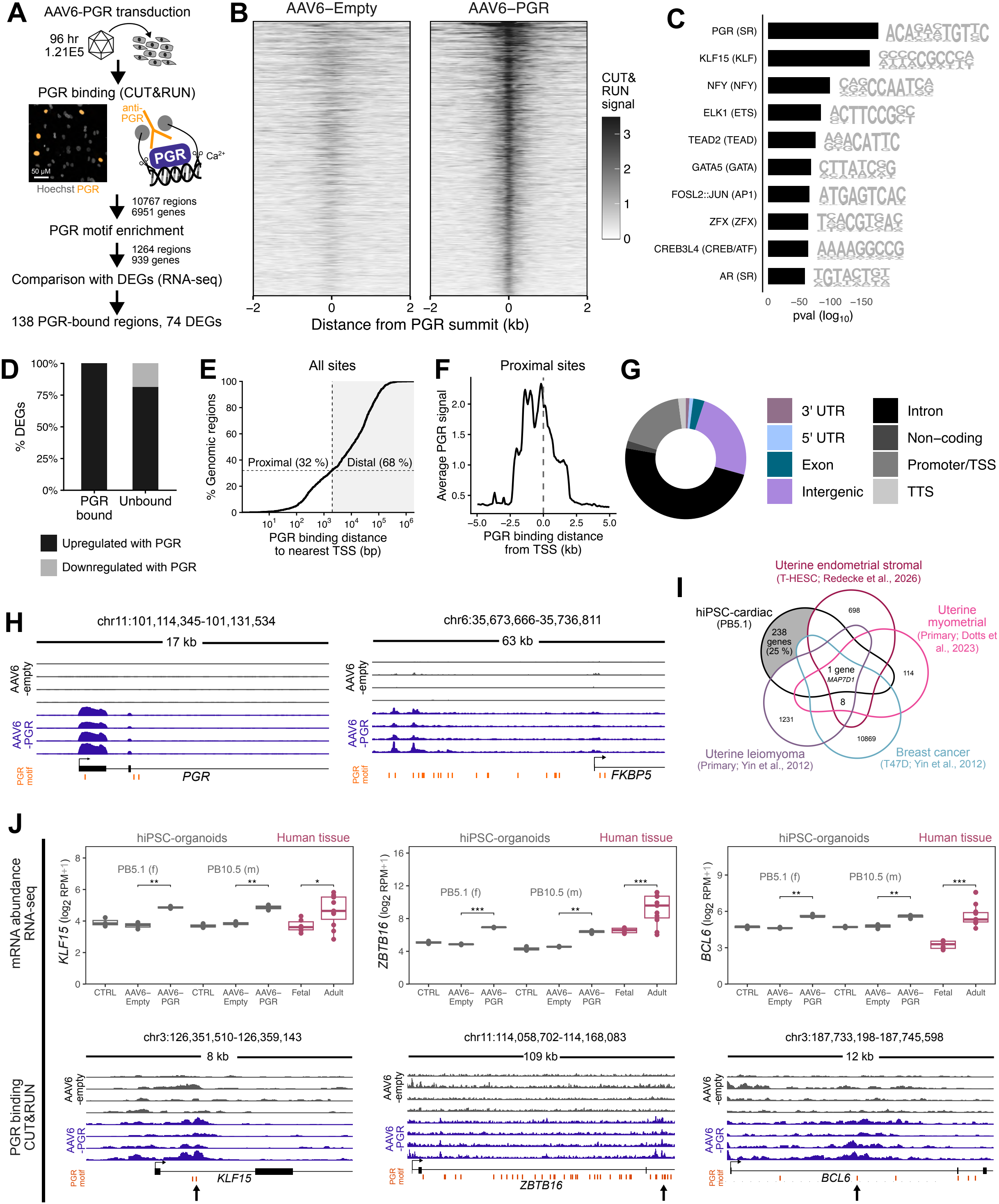
CUT&RUN analysis of PGR binding targets in hiPSC-cardiac cells. (A) Schematic for identification of PGR binding targets in hiPSC-cardiac cells using CUT&RUN. HiPSC-cardiac monolayers were transduced with AAV6-PGR or AAV6-Empty for 96 hr prior to harvest. CUT&RUN was performed using an antibody targeting the progesterone receptor, identifying 10,767 PGR-bound genomic regions assigned to 6951 genes by HOMER post-filtering for peaks present in the AAV6-Empty dataset. Transcription factor motif enrichment analysis was performed and peaks proximal to the PGR binding motif were filtered for, resulting in 1,264 genomic regions (939 genes). Of these, 138 PGR-bound genomic regions, assigned to 74 genes, were identified as differentially expressed ((|log2 fold change| > 0.32, padj < 0.01) by RNA-seq with AAV6-PGR transduction compared to AAV6-Empty. (B) CUT&RUN PGR signal relative to peak summits for the 1264 PGR-bound regions with PGR motifs identified with AAV6-PGR transduction. Data shown for the consensus (merged) peaks from 4 biological repeats per condition. The respective genomic regions for AAV6-Empty are shown (left) for comparison. (C) De novo transcription factor motif enrichment for the 10,767 peaks specific to AAV6-PGR (AAV6-Empty peaks filtered out). Motifs were searched in the region +/− 200 bp relative to each peak summit using HOMER (findmotifsgenome.pl). (D) Percentage of differentially expressed genes identified by RNA-seq in hiPSC-cardiac organoids transduced with AAV6-PGR identified by CUT&RUN as PGR-bound (AAV-PGR peaks with a PGR motif). Genes are classified as upregulated by PGR (log2 fold change > 0.32, padj < 0.01) or downregulated by PGR (log2 fold change < –0.32, padj < 0.01). (E) Cumulative plot of PGR-bound genomic regions relative to the nearest transcriptional start site (TSS), annotated using HOMER. Genomic regions below 2 kb to the nearest TSS are classified as ‘proximal’ and further than 2 kb as ‘distal’. (F) CUT&RUN PGR signal around the peak summit for AAV6-PGR transduced hiPSC-cardiac cells for PGR-bound regions within 2 kb of the nearest TSS (proximal regions). (G) Distribution of region types annotated using HOMER for PGR-bound genomic regions associated with a PGR motif. (H) CUT&RUN PGR signal for 4 individual biological replicates per condition around the PGR and FKBP5 (PGR prototypical target) genomic regions for AAV6-Empty (black) and AAV6-PGR (blue) transduced cells. Occurrences of the PGR motif in the displayed genomic region are shown in orange. (I) Venn diagram displaying overlap of PGR-bound regions in this study (CUT&RUN; 939 genes) compared to four published datasets (ChIP-seq) assessing breast cancer cells (15349) and three types of uterine cells: endometrial stromal (3069 genes), leiomyoma (4898 genes) and myometrial (270 genes). The only gene detected in all five datasets is MAP7D1. Numbers in outer sections show the number of cell-type specific PGR-bound genes identified per study, with 238/939 (25 %) genes detected in hiPSC-cardiac cells unique to this dataset. 8 genes were detected in all datasets except hiPSC-cardiac cells. (J) RNA-seq quantification of mRNA abundance (reads per million; RPM) of KLF15, BCL6 and ZBTB16 siRNA simultaneous with modRNA transfection in hiPSC-cardiac monolayers (black) and in purified cardiomyocytes from human heart tissue developmentally stratified (magenta; dataset originally from Sim et al., 2021). Below are tracks with CUT&RUN PGR signal for 4 individual biological replicates per condition around the associated genomic regions for KLF15, BCL6 and ZBTB16 for AAV6-Empty (black) and AAV6-PGR (blue) transduced cells. Occurrences of the PGR motif in the displayed genomic region are shown in orange.

The PGR motif was the top enriched motif in unbiased de novo transcription factor motif analysis of the 400 bp (+/− 200 bp) regions surrounding identified PGR-bound peak summits (**Figure 3C**). The PGR-bound regions were also enriched for binding motifs of several transcription factors with known roles in cell-cycle regulation, including KLF15 (Ray and Pollard, 2012), the Hippo/YAP transcriptional effector TEAD2 (Ota and Sasaki, 2008), the AP1 complex (Angel and Karin, 1991) and ELK1, which lies downstream of the Ras-Raf-MAPK pathway (Kalampounias et al., 2025) (**Figure 3C**). While we did not identify direct PGR binding to the genomic locus of the cell cycle inhibitor *CDKN1A*, which lacks a canonical progesterone response element (Owen et al., 1998), enrichment of cell cycle transcription factor motifs at PGR-bound loci is in line with the mechanism of PGR regulation of cell cycle genes in breast cancer cells via association with SP1 or AP1 (Cicatiello et al., 2004; Owen et al., 1998).

To determine the effect of PGR binding on transcriptional output, we examined the direction of expression changes according to RNA-seq (Figure 1) of the high-confidence PGR-bound targets (**Figure 3D**). All 74 genes associated with PGR-bound motifs that showed differential expression were upregulated with PGR expression (Fisher’s exact test, p = 1.7 x 10^-6^). Moreover, genes upregulated following PGR expression (e.g. *MYH6* and *PDK4*) also showed PGR occupancy at their associated cis-regulatory elements, with 74/371 (20 %) upregulated genes PGR-bound compared to 614/16,585 (3.7 %) unchanged genes, indicating a 5-fold enrichment of PGR binding in upregulated genes (**Figure 3D**). Conversely, none of the 68 PGR-downregulated genes according to RNA-seq were PGR-bound, implying that repression of these genes is indirectly regulated by PGR. Together, these data suggest that PGR primarily functions as a transcriptional activator in cardiac cells.

We assessed the location of the PGR-binding sites containing a PGR motif relative to the transcriptional start site (TSS) to the nearest gene, annotating according to the Human Genome Assembly (hg38). The majority (68 %) of PGR-bound sites were > 2 kb from the nearest TSS, showing that PGR predominantly acts at distal enhancers with long-range action (**Figure 3E**). For TSS-proximal PGR-bound sites (< 2 kb from TSS), PGR typically bound upstream of the TSS, indicating direct interaction with gene promoters (**Figure 3F**). HOMER annotation of region-types in all PGR-bound sites with a PGR motif showed that 48 % were intronic, 24 % were intergenic, and only 18 % were in gene promoters (**Figure 3G**). Of the PGR-binding sites located in introns, 29 % were in Intron 1, which is a typical transcription factor binding pattern (Fuxman Bass et al., 2014). PGR binding was rarely observed in protein coding regions (3 %), though a notable exception is at the *PGR* locus itself, which showed strong PGR binding signal in the first two exons (**Figure 3H**), indicating that PGR autoregulates in cardiomyocytes. Assessment of the prototypical PGR target *FKBP5* showed long-range distal PGR binding in the intergenic region upstream of the *FKBP5* TSS (**Figure 3H**).

### PGR gene regulatory mechanisms are highly cell type-specific

We compared the PGR-bound sites we identified in hiPSC-cardiac cells to PGR-bound genomic regions with gene annotation published for other cell types. We used three studies profiling PGR-binding using Chromatin Immunoprecipitation (ChIP)-seq in female reproductive tissue subtypes: uterine endometrial stromal cells (T-HESC cell line; Montague Redecke et al., 2025), primary uterine myometrial cells (Dotts et al., 2023), uterine leiomyoma cells (primary benign tumour cells; Yin et al., 2012), and breast cancer cells (T47D cell line; Yin et al., 2012) (**Figure 3I and Figure S3C**).

The prototypical PGR targets *EGFR* (Hernández-Hernández et al., 2012) and *FKBP5* (Hubler et al., 2003) were identified in 4/5 PGR-binding datasets, including hiPSC-cardiac cells, while *PER1* and *ERRFI1* were in 3 datasets. Eight genes were identified in all four alternative datasets and were absent in the cardiac dataset: *KDM4A*, *IRAG1*, *DCAF5*, *CHSY1*, *TNS4*, *SEPTIN9*, *LAMA3* and *GNA14* (**Figure 3I and Figure S3C**). In addition, every dataset contained several genes unique to that dataset. 238 PGR-bound genes (with a PGR motif) were specific to cardiac cells, corresponding to 25 % of the genes associated with cardiac PGR-bound regions (**Figure 3I and Figure S3C**). Together, these data suggest that PGR has shared regulatory roles across cell types but genomic context coordinates the cell-type specific target genes. In cardiomyocytes, due to the low number of high confidence PGR-bound cardiac-specific genes (238), no pathway was statistically significant following Benjamini-Hochberg correction for over-representation analysis. Nevertheless, using the raw values, PGR-bound cardiac-specific genes displayed enrichment for pathways associated with muscle contraction and metabolism (positive regulation of protein catabolic process) suggesting that PGR may play a cardiac-specific role in muscle differentiation (**Figure S3D**).

#### PGR directly upregulates expression of the adult cardiomyocyte transcription factors *BCL6*, *KLF15* and *ZBTB16*

Three transcription factors were bound and directly upregulated by PGR: *KLF15* and the ZBTB family transcription factors *BCL6* and *ZBTB16* (**Figure 3J**). All three transcription factors are upregulated in adult human cardiomyocytes compared to fetal cardiomyocytes (Sim et al., 2021; Mehdiabadi et al., 2022), suggesting a potential link to postnatal cardiac maturation (**Figure 3J**). We additionally identified enrichment of KLF15 motifs in PGR binding sites in cardiac cells (**Figure 3C**), which is consistent with prior studies showing that fetal cardiomyocytes shift towards KLF15-dependent transcription in adulthood (Noack et al., 2019; Quaife-Ryan et al., 2020). Using CUT&RUN, we identified that PGR displays a typical transcription factor binding pattern suggestive of enhancer activity (Fuxman Bass et al., 2014), binding to the first intron of *KLF15* and *BCL6* and to the third intron of *ZBTB16* (**Figure 3J**). Moreover, RNA-seq revealed that PGR expression significantly upregulated *KLF15*, *BCL6* and *ZBTB16* on the transcriptomic level (**Figure 3J**). Taken together these data indicate that PGR acts primarily as a transactivator and drives the expression of other transcription factors.

### modRNA-PGR delivery in cardiac monolayers shifts the transcriptome from a fetal-like to adult-like cardiac signature

Having identified the transcriptional response to PGR in hiPSC-cardiac organoids using RNA-seq (**Figure 1**), we investigated the effect of PGR expression on the transcriptome of cardiac monolayers. For this, we used modRNA as an orthogonal approach to AAV for PGR delivery to identify PGR-mediated responses distinct from AAV-mediated responses (**Figure 4A**). ModRNA transfection induced high PGR expression in hiPSC-cardiac monolayers that was significantly, but not completely, reduced by simultaneous transfection with PGR siRNA (**Figure S4A-C**). The combination of modRNA and siRNA transfection had no effect on cell viability (**Figure S4D**).

**Figure 4:**
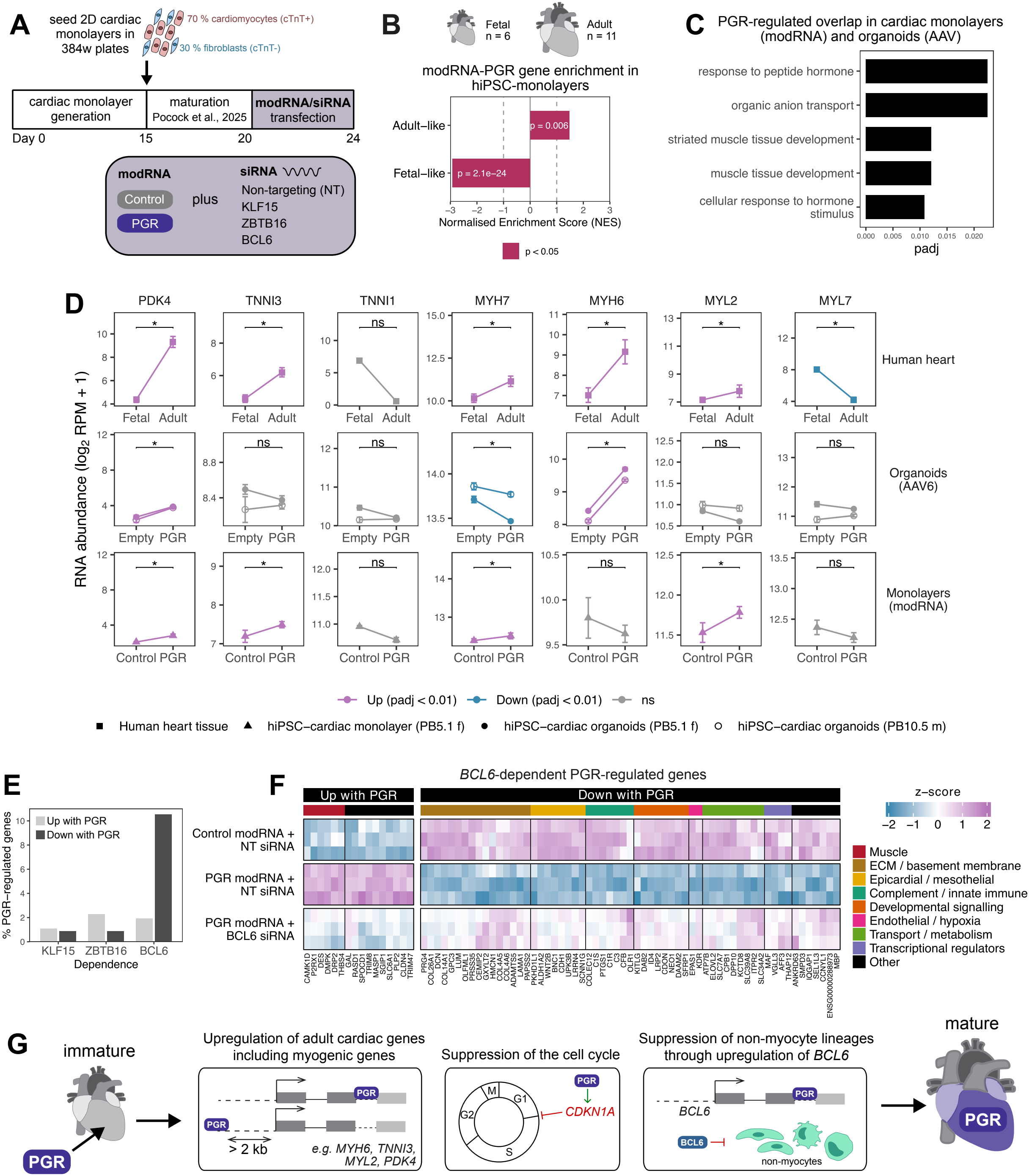
PGR expression in hiPSC-cardiac monolayers by modRNA augments an adult-like transcriptional signature mediated by transcriptional repression by BCL6. (A) Schematic of protocol for modRNA expression of PGR. Cardiac monolayers were generated using the described 15 day protocol (Voges et al., 2023b) then matured using directed differentiation (Pocock et al., 2025) prior to 48 hr transfection. For panels E-F, modRNA transfection was combined with siRNA-mediated knockdown of PGR-regulated transcription factors (KLF15, ZBTB16 and BCL6). 48 hr post-transfection, cells were fixed and either stained or used for RNA-seq. (B) Gene set enrichment analysis of PGR-regulated genes identified by RNA-seq analysis of hiPSC-cardiac monolayers expressing PGR delivered by modRNA for adult versus fetal cardiac gene sets from human cardiac tissue (Sim et al., 2021). A normalised enrichment score (NES) > 1 indicates positive enrichment. (C) Gene set enrichment analysis of overlapping PGR-regulated genes identified by RNA-seq analysis of hiPSC-cardiac organoids transduced with AAV6-PGR and hiPSC-cardiac monolayers transfected with PGR modRNA. (D) Expression of genes associated with ventricular cardiomyocyte maturation quantified by bulk RNA-seq of human heart tissue stratified as fetal or adult (Sim et al., 2021), hiPSC-cardiac organoids transduced with AAV6-PGR or AAV6-Empty, and hiPSC-cardiac monolayers transfected with PGR or control modRNA. (E) Percentage of differentially regulated genes by PGR dependent on expression of KLF15, BCL6 or ZBTB16. PGR was expressed in hiPSC-cardiac monolayers using modRNA while KLF15, BCL6 or ZBTB16 were simultaneously knocked down. Differential expression was identified using DESeq2. PGR-regulated genes were identified by a fold change of 25 % (|log2 fold change| > 0.32, padj < 0.01) for PGR modRNA compared to control modRNA. Of these genes, KLF15/BCL6/ZBTB16-dependent genes were identified as a fold change of 25 % (|log2 fold change| > 0.32, padj < 0.01) in the opposing direction of PGR-regulation, i.e. a reversal in expression towards baseline/PGR-absent expression. (F) RNA-seq quantification of mRNA abundance of BCL6-dependent genes for hiPSC-cardiac monolayers transfected with control modRNA with non-targeting (NT) siRNA, PGR modRNA with NT siRNA, or PGR modRNA with BCL6 siRNA. Data are shown for three biological repeats per condition and z-score normalised per gene. (G) Overview of three mechanisms in which PGR shifts the transcriptomic profile of hiPSC-cardiac cells towards an adult-like cardiac signature observed in human heart tissue. 1: PGR expression upregulates genes associated with adult myocardium, including the direct PGR binding targets MYH6 and PDK4. PGR binds to genomic regions distal to associated upregulated genes, typically in intronic or intergenic regions. 2: PGR suppresses the cell cycle by regulating the expression of cell cycle regulators including CDKN1A. 3: PGR downregulates genes associated with non-myocyte lineage through PGR binding to the genomic locus of the transcriptional repressor BCL6, which is upregulated by PGR and upregulated in the adult heart.

Similar to AAV-mediated PGR expression in cardiac organoids, PGR modRNA delivery in hiPSC-cardiac monolayers shifted the transcriptome towards an adult-like cardiac signature based on benchmarking to primary human cardiomyocytes (**Figure 4B**). However, modRNA-PGR expression in cardiac monolayers was also associated with repression of the fetal-like cardiac signature, suggesting an additional layer of fetal-to-adult rewiring in less mature hiPSC-derived cardiomyocytes. Integrating the genes regulated by modRNA-PGR in cardiac monolayers with AAV6-PGR in cardiac organoids (**Figure 4C**) identified overall enrichment of genes associated with muscle development and hormone response. Therefore, PGR expression by two distinct delivery methods (AAV and modRNA) in hiPSC-cardiac models is associated with up-regulation of genes related to muscle development and induction of an adult-like cardiac transcriptional signature.

When comparing the PGR-regulated genes identified in hiPSC-cardiac cells using the three multiomics methods: CUT&RUN in monolayers with AAV6-PGR, RNA-seq in organoids with AAV6-PGR, and RNA-seq in monolayers with PGR modRNA (**Figure S4E**), we found 27 genes spanning all three datasets and 207 genes (including *BCL6*) present in 2/3 datasets (**Figure S4E**). The genes in all three datasets included markers of mature cardiac metabolism *SLC25A4* (solute carrier family 25 member 4), *PDK4* (pyruvate dehydrogenase kinase 4), and *KLF15*. *SLC25A4* encodes a mitochondrial ADP/ATP carrier (SLC25A4/ANT1) involved in oxidative phosphorylation and is highly expressed in post-mitotic cardiac and skeletal muscle cells (Li et al., 1989; Ruprecht and Kunji, 2020). PDK4 inhibits the pyruvate dehydrogenase complex and so diverts metabolism from glucose oxidation to fatty acid oxidation (Jeoung and Harris, 2010), and KLF15 is a master regulator of cardiac lipid and branched-chain amino acid metabolism (Prosdocimo et al., 2014). Thus, PGR directly upregulates the expression of genes associated with metabolic pathways active in adult myocardium.

We then established whether PGR upregulates the expression of cardiac markers used to assess ventricular cardiomyocyte maturation in the field: *TNNI3* (versus *TNNI1*), *MYH6*, *MYH7*, *MYL2* (versus *MYL7*), and *PDK4* (Pocock et al., 2025; Porrello et al., 2026). Postnatal cardiomyocyte maturation involves a shift from the Troponin I isoforms *TNNI1* to *TNNI3*, with an increase in *TNNI3* used as a benchmark for cardiomyocyte maturation (Pocock et al., 2025). In addition, cardiomyocyte maturation involves an increase in both the myosin heavy chain genes *MYH6* and *MYH7* (Sim et al., 2021), with a shift towards *MYH7* as the dominant adult isoform in humans (Reiser et al., 2001). *MYL2* and *MYL7* are associated with maturation of ventricular and atrial cardiomyocytes, respectively (Bizy et al., 2013). In hiPSC-cardiac organoids, AAV6-PGR expression upregulated *PDK4* and *MYH6* expression, but downregulated *MYH7* expression (**Figure 4D**). In hiPSC-cardiac monolayers, PGR delivery by modRNA upregulated *PDK4*, *TNNI3*, *MYH7* and *MYL2* expression (**Figure 4D**). These data suggest that PGR expression may have a more significant pro-maturation effect in hiPSC-cardiac monolayers, which may be related to the lower baseline expression of *PGR* in monolayers compared to organoids (**Figure 1E**). Altogether, our data suggest that PGR expression enhances some of the key markers of adult cardiomyocyte maturation, but additional gene regulatory mechanisms are likely required to induce the full maturation program.

### *BCL6* partially mediates PGR-regulated gene repression

Since the transcription factors *BCL6, KLF15* and *ZBTB16* were upregulated by and directly bound by PGR in hiPSC-cardiac monolayers (**Figure 3J**), we sought to identify whether these transcription factors are co-regulators of the PGR-mediated transcriptional program. Therefore, we performed RNA-seq following combined PGR delivery by modRNA with siRNA-mediated knockdown of these genes in hiPSC-derived cardiac monolayers (**Figure 4A,E,F**). We then determined the proportion of gene expression changes dependent on *BCL6, KLF15*, or *ZBTB16* using RNA-seq. Knockdown of *KLF15* or *ZBTB16* altered only 1.1 % and 2.2 % of PGR-upregulated genes, respectively, and 0.9 % and 0.9 % of PGR-downregulated genes, respectively (**Figure 4E**). In contrast, 10.5 % of PGR-downregulated genes were dependent on *BCL6* expression, compared to only 1.9 % of PGR-upregulated genes (**Figure 4E,F and Figure S4F,G**). These data are in line with previous identification of *BCL6* as a transcriptional repressor (Ranuncolo et al., 2007). Since no PGR-bound gene was downregulated (**Figure 3**), our data suggest that the repressive effects of PGR in cardiomyocytes are indirect and partially mediated by *BCL6*, which is itself a direct PGR target gene.

Next, we categorised the PGR/BCL6-regulated genes using published functional characterisation and identified broad categories (**Figure 4F**). The PGR-upregulated genes dependent on *BCL6* were related to muscle development and signalling, e.g. the muscle-specific intermediate filament gene desmin (*DES*) and calcium/calmodulin-dependent protein kinase type 1D (*CAMK1D*) (**Figure 4F**). In contrast, the PGR-downregulated *BCL6*-dependent genes were related to non-cardiomyocyte lineage programs, including fibroblast-like (ECM), epicardial, immune and endothelial cell types (**Figure 4F**). Together, these data suggest that the PGR-BCL6 signalling axis in cardiac cells represses mesenchymal, epicardial and inflammatory gene programs while reinforcing cardiomyocyte identity.

Taken together, our data characterising the PGR gene regulatory program in hiPSC-cardiac models provide evidence that *PGR* expression increases hiPSC-cardiomyocyte maturation through reinforcement of muscle signalling, repression of the cell cycle (**Figure 1 and 2**), and upregulation of *BCL6* to drive repression of non-myocyte gene programs (**Figure 4G**).

## DISCUSSION

In humans, cardiomyocytes undergo extensive transcriptional remodelling from fetal development to adulthood resulting in maturation of almost every facet of cardiac physiology (Butera et al., 2026; Porrello et al., 2026). Here, guided by known transcription factor profiles driving maturation of the human heart (Sim et al., 2021), we provide evidence that transcription factor expression can be used to forward program hiPSC-cardiac models towards a more mature transcriptional state. We show that expression of the steroid hormone receptor PGR matures two types of hiPSC-cardiac models: multicellular 3D cardiac organoids cultured under mechanical loading with metabolic maturation conditions (Pocock et al., 2025), and less mature 2D cardiac monolayers, which are more amenable to high-throughput screening (Hyslop et al., 2026). Overall, PGR expression rewires the transcriptome of hiPSC-cardiac cells towards a more mature adult-like cardiac gene signature in both models, but additionally represses fetal-like genes in cardiac monolayers.

Mechanistically, we identified that PGR functions as a transcriptional activator in cardiac cells by binding to genomic regions typically distal to the transcriptional start sites of PGR-upregulated genes, with preferential binding to intronic and intergenic regions. PGR also indirectly represses gene expression, which is mediated in part through direct PGR binding to and upregulation of the transcription factor *BCL6*. BCL6 is a well characterised transcriptional repressor best known for its role in the development and function of immune cells, primarily lymphoid and myeloid cells (Polo et al., 2007; Liongue et al., 2024). However, BCL6 clearly has roles outside of the immune system during development, since *Bcl6*-knockout mice have reduced postnatal growth including impaired development of adipose tissues (Yoshida et al., 1999). Here, we show that PGR upregulation of BCL6 downregulates genes associated with non-cardiomyocyte lineages, including several genes associated with the immune system (e.g. *C1R* and *C1S*), as well as ECM/basement membrane and epicardial genes. These data suggest that the PGR-BCL6 signalling axis reinforces cardiomyocyte identity in hiPSC-cardiac monolayers. In addition, BCL6-mediated repression of immune– and fibrosis-related genes is consistent with known anti-inflammatory functions of BCL6 in mature cardiomyocytes (Yoshida et al., 1999) and BCL6-mediated suppression of cardiac fibroblast activation (Ni et al., 2019). Our finding that BCL6 mediates PGR-dependent regulation of genes related to muscle development is also consistent with reports of *Bcl6* upregulation during myotube differentiation (Albagli-Curiel et al., 1998) and reduction of skeletal muscle mass caused by muscle-specific *Bcl6* ablation in mice (Ramachandran et al., 2024). Since our CUT&RUN analysis identified direct binding of PGR to its transcriptional motif in an enhancer region of the *BCL6* gene, this study provides a potential upstream regulatory mechanism for BCL6 that may be relevant to other tissues.

Our study also highlights that transcription factors can play diverse roles in distinct tissues during human development. PGR is best characterised in the female reproductive system, where it responds to large amounts of progesterone synthesised by the ovaries during the menstrual cycle and by the placenta during pregnancy (Kumar and Magon, 2012; Ziomkiewicz et al., 2012). However, our identification of PGR as a regulator of human cardiac maturation in both female (PB5.1 hiPSCs) and male (PB10.5 hiPSCs) systems is in line with other known non-reproductive functions of PGR including in the developing central nervous system where it also plays a role in cortical maturation (Gago et al., 2001; Wagner, 2008; González-Orozco and Camacho-Arroyo, 2019). Progesterone sensitivity has been shown to impact sex-specific differentiation of the brain in regions not just related to reproductive function but also cognitive function (Shughrue et al., 1991; Witt et al., 1995). Therefore, PGR may play a broad role in postnatal tissue maturation during human development.

Finally, since eukaryotic cell differentiation is driven by the co-ordinated activity of multiple transcription factors, as well as epigenetic regulators, we speculate that the inclusion of additional factors could be used to further enhance the maturation of PSC-derived cardiac models. Although PGR induced partial forward programming of PSC-derived cardiomyocytes towards a more mature adult-like state, many genes still remained fetal-like. Combining PGR with additional pro-maturation transcription factors could be implemented in the future to further enhance the maturation of hiPSC-derived cardiac models. Similar approaches have been used for forward programming of cell differentiation in other systems. For example, hiPSC-hepatocytes can be derived by combined expression of the transcription factors *HNF1A*, *HNF6*, and FOXA3 (Tomaz et al., 2022) and hiPSC-microglia can be differentiated with a cocktail of six transcription factors (Dräger et al., 2022).

In conclusion, we show that PGR expression can be used to enhance the maturity of hiPSC-cardiac models as defined by transcriptional profile, with increased expression of genes associated with muscle development, suppression of cell cycle activity and non-myocyte signalling, and upregulation of transcription factors associated with the adult heart. Importantly, through the use of human model systems, our data provide species-relevant insight into PGR-dependent gene regulatory programs during human heart development.

## RESOURCE AVAILABILITY

### Lead contact

Further information and requests for resources and reagents should be directed to the corresponding authors.

### Materials availability

Materials generated for this study are available from the lead contact upon request with an MTA.

### Data and code availability

All RNA-seq and CUT&RUN data have been deposited on GEO with the accession IDs: GSE356657 (CUT&RUN), GSE358093 (bulk RNA-seq with organoids transduced with AAV6), and GSE357896 (bulk RNA-seq with monolayers transfected with modRNA/siRNA). Any additional information required to reanalyse the data reported in this paper is available from the Corresponding authors upon request.

## ACKNOWLEDGEMENTS

D.A.E. and E.R.P. are supported by Novo Nordisk Foundation Center for Stem Cell Medicine (reNEW) (Grant Number: NNF21CC0073729). This work was supported by the National Health and Medical Research Council of Australia (E.R.P., Investigator Grant GNT2008376), the Medical Research Future Fund (J.W.M., E.R.P. and D.A.E.; MRF2024440), the Heart Foundation of Australia (J.W.M.; 107192), New South Wales Office of Health and Medical Research (J.W.M.) and the Royal Children’s Hospital Foundation (E.R.P., D.A.E.). We thank Advanced Genomic Services (AGRF Ltd. Melbourne-Australia; RNA-seq and CUT&RUN support), the MCRI Stafford Fox Drug Discovery Facility (supported by Phenomics Australia as part of the National Collaborative Research Infrastructure Strategy program) and the MCRI Flow Cytometry and Imaging Facility. MCRI is supported by the Victorian Government’s Operational Infrastructure Support Program. We acknowledge in-kind support from Messenger Bio in LNP-siRNA generation. We thank Jessica Tang and the MCRI Bioinformatics team for advice regarding multiomics analysis.

## AUTHOR CONTRIBUTIONS

F.B., E.R.P., D.A.E., J.E.H., K.I.W. and J.M.P. conceptualised the study. F.B., J.L.H., and E.S. performed experiments. F.B., J.R., J.L.H., R.F.L., A.M., and P.V. analysed data. S.R.H., J.L.H. and F.B. generated schematics. A.H. provided support for high-throughput screening. E.S.N., A.G.E., E.B.K., J.W.M., and J.E.H provided materials and reagents. E.R.P. and D.A.E. obtained funding and supervised the project. F.B. drafted the manuscript. E.R.P. and D.A.E. edited the manuscript. All authors approved the manuscript for submission.

## STAR METHODS

KEY RESOURCES TABLE.

| REAGENT or RESOURCE | SOURCE | IDENTIFIER |
|---|---|---|
| Antibodies |  |  |
| Mouse anti-Ki-67 (8D5), use 1:2000 (2D) or 1:400 (organoids) | Cell Signaling Technology | 9449 |
| Rabbit anti phospho-Rb (Ser807/811) (D20B12), use 1:2000 (2D) or 1:400 (3D organoids) | Cell Signaling Technology | 8516 |
| Mouse anti-Cardiac Troponin T [1C11], use 1:1200 | Abcam | ab8295 |
| Rabbit anti-Progesterone Receptor A/B (D8Q2J), use 1:2000 | Cell Signaling Technology | 8757 |
| Goat anti-Rabbit IgG (H+L) Highly Cross-Adsorbed Secondary Antibody, Alexa Fluor 488 | Invitrogen | A-11034 |
| Goat anti-Mouse IgG1 Cross-Adsorbed Secondary Antibody, Alexa Fluor 647 | Invitrogen | A-21240 |
| Goat anti-Rabbit IgG (H+L) Cross-Adsorbed Secondary Antibody, Alexa Fluor 568 - A-11011 | Invitrogen | A-11011 |
| Anti-α-Actinin (Sarcomeric)-FITC, use 1:100 | Miltenyi Biotec | 130-119-766 |
| Anti-Cardiac Troponin T-VioBlue, use 1:50 | Miltenyi Biotec | 130-120-402 |
| Chemicals, Peptides and Recombinant Proteins |  |  |
| Hoechst 33342, trihydrochloride trihydrate | Invitrogen | H3570 |
| Fixation Medium (Medium A) | Invitrogen | GAS001S100 |
| Permeabilization Medium (Medium B) | Invitrogen | GAS002S100 |
| TritonX-100 | Sigma-Aldrich | T8787 |
| Paraformaldehyde (formaldehyde) 16% aqueous solution | ProSci Tech | C004-100 |
| Bovine Serum Albumin | Bovostar | BSAS-AU |
| MEM Non-Essential Amino Acids Solution (100X) | Gibco | 11140076 |
| B-27 Supplement, minus insulin | Gibco | A1895601 |
| B-27 Supplement, serum free | Gibco | 17504044 |
| B-27 Supplement, minus progesterone | James Hudson (QIMR) | N/A |
| L-Ascorbic acid 2-phosphate sesquimagnesium salt hydrate | Sigma-Aldrich | A8960 |
| Matrigel Matrix, hESC-Qualified | Corning | 354277 |
| Penicillin-Streptomycin | Gibco | 15-140-122 |
| BMP4 | R&D Systems | 314-BP |
| Activin A | R&D Systems | 338-AC |
| IWP4 | STEMCELL Technologies | 72554 |
| PDGF-BB | R&D Systems | 220-BB |
| FGF-2/bFGF | R&D Systems | 233-FB |
| Aprotinin | MedChem Express | HY-P0017 |
| mTeSR Plus | STEMCELL Technologies | 100-0276 |
| mTeSR 1 | STEMCELL Technologies | 85850 |
| RPMI 1640 Medium, GlutaMAX Supplement | Gibco | 61870036 |
| DMEM, no glucose, no glutamine, no phenol red | Gibco | A1443001 |
| Y-27632 ROCK inhibitor | Selleck Chemicals | S6390 |
| CHIR 99021 | In Vitro Technologies | 4423 |
| DY131 | MedChem Express | HY-15483 |
| MK8722 | MedChem Express | HY-111363 |
| Janelia Fluor 646 HaloTag Ligand | Promega | HT1060 |
| Progesterone | Merck | P8783 |
| Lipofectamine RNAiMAX | Thermo Fisher Scientific | 13778150 |
| Deposited Data |  |  |
| RNA-seq data: hiPSC-cardiac organoids transduced with AAV6 | This study | GEO accession ID: GSE358093 |
| RNA-seq data: hiPSC-cardiac monolayers transfected with modRNA and siRNA | This study | GEO accession ID: GSE357896 |
| CUT&RUN data | This study | GEO accession ID: GSE356657 |
| Experimental Models: Cell Lines |  |  |
| PB10.5 hiPSCs | Vlahos et al., 2019 |  |
| PB5.1 hiPSCs | Vlahos et al., 2019 |  |
| Oligonucleotides |  |  |
| ON-TARGETplus 2.0 Human *PGR* (5241) siRNA - SMARTpool | Dharmacon | L2-003433-01-0005 |
| ON-TARGETplus 2.0 Non-targeting Pool | Dharmacon | D2-001810-10-05 |
| ON-TARGETplus 2.0 Human *BCL6* siRNA - SMARTpool | Dharmacon | L2-011591-01-0005 |
| ON-TARGETplus 2.0 Human *KLF15* (28999) siRNA - SMARTpool | Dharmacon | L2-006975-01-0005 |
| ON-TARGETplus 2.0 Human *ZBTB16* (7704) siRNA - SMARTpool | Dharmacon | L2-018719-01-0005 |
| Recombinant DNA |  |  |
| ACTN2-Scarlet | James McNamara & Ellen Keen | N/A |
| Software and Algorithms |  |  |
| DESeq2 | Love et al., 2014 | DOI: 10.18129/B9.bioc.DESeq2<br>RRID: SCR_015687 |
| clusterProfiler | Yu et al., 2012 | https://github.com/YuLab-SMU/clusterProfiler RRID: SCR_016884 |
| Cardiac organoid contractility (pole tracking) analysis | Mills et al., 2017 | N/A |
| RStudio: Integrated Development Environment for R | Posit team | https://www.r-project.org/ RRID: SCR_000432 |
| CellProfiler | Carpenter et al., 2006 | http://cellprofiler.org RRID: SCR_007358 |
| FIJI (ImageJ) | Schindelin et al., 2012 | http://fiji.sc/ RRID: SCR_002285 |
| CellPathFinder | Yokogawa | N/A |

## EXPERIMENTAL MODELS

### Human Pluripotent and Embryonic Stem Cells

PB10.5 (male) and PB5.1 (female) human hiPSCs were obtained from Vlahos et al., (2019). As described in their study, hiPSCs were reprogrammed from peripheral blood mononuclear cells using Sendai virus and karyotyped as normal.

## METHOD DETAILS

### Human induced pluripotent stem cell culture

HiPSCs were maintained in Matrigel-coated flasks in mTeSR Plus in a 37 °C incubator. PB10.5 parental and reporter lines were passaged using TrypLE (Thermo Fisher Scientific #12605093) and the PB5.1 line using ReLeSR (StemCell Technologies, #100-0484).

### HiPSC-cardiac differentiation

HiPSCs were differentiated into cardiac monolayers as previously described (Voges et al., 2023b). Four days prior to differentiation (day –4), hiPSCs were seeded onto Matrigel-coated flasks and cultured in mTeSR Plus. On day -1, culture media was replaced with mTeSR One. The base for differentiation media was RPMI 1640 Medium with GlutaMAX Supplement (Thermo Fisher Scientific, #61870036) containing 200 μM AA2P, 1% penicillin–streptomycin, referred to as ‘base media’.

On days 0, 1 and 2, culture media was replaced with base media supplemented with 2 % B-27 minus insulin (Thermo Fisher Scientific, #A1895601), Activin A (9 ng/ml), BMP-4 (5 ng/ml), FGF-2 (5 ng/ml) and CHIR99021 (1 µM). On day 3, cells were treated with base media supplemented with 2 % B-27 minus insulin and IWP-4 (5 µM, StemCell Technologies) at double volume. On day 6, 8 and 10 cells were treated with base media with 2% B-27 (including insulin, Thermo Fisher Scientific, #17504044) and IWP-4 (5 µM), with double volume on day 10. The final media change was performed on day 13, with base media with 2% B-27 including insulin.

### Harvesting day 15 hiPSC-cardiac monolayers

Differentiated cells were washed with Versene solution (Thermo Fisher Scientific, #15040066) and detached in a 37 °C incubator using pre-warmed Trypsin-EDTA for 15 min (3 ml per t25 flask). To deactivate the Trypsin, 3 ml mix of Fetal Bovine Serum (FBS) and Versene (1:1) was added. Cells were filtered with a 100 µm cell strainer prior to counting. For seeding, cells resuspended in base media with 2% B-27 including insulin and 10 µM ROCK inhibitor Y-27632 and added to 384-well PerkinElmer phenoplates (80 µl/well). For cryopreservation, cells were resuspended in CryoStor CS10 (StemCell Technologies #07930) for cryopreservation.

### 2D culture of hiPSC-cardiac cells and adeno-associated virus (AAV) transduction

HiPSC-cardiac cells were maintained in a 37 °C incubator at 80 % humidity and 5 % CO_2_. On day 16 and 17, media was refreshed with ROCKi-free base media with 2% B-27 including insulin. For experiments in the absence of siRNA, all hiPSC-cardiac culture remained in base media with 2 % B-27 including insulin for the experiment duration, including AAV transductions. AAV transductions were performed on day 20 and day 22 (same conditions as day 20) for 96 hr treatment.

AAV6 packaging was purchased from VectorBuilder. AAV transduction was performed at a multiplicity of infection (MOI) of 1.21e5 unless otherwise stated.

### HiPSC-cardiac organoid generation and culture

HiPSC-cardiac organoids were generated according to our protocol described in Pocock et al., 2025. Heart-Dyno inserts were manufactured using the SYLGARD 184 Silicone Kit (PDMS) at a 10:1 ratio of polymeric base to the crosslinking curing agent poured into an aluminium mould. The same PDMS mixture was used to attach an insert to each well of a 96-well PerkinElmer phenoplate, left for 24 hr to cure then cleaned using 80% ethanol for a minimum of 2 hr. Following drying, plates were exposed to ultraviolet light for a minimum of 40 minutes prior to use.

Per 96-well plate, 6.6 million iPSC-cardiac cells (day 15) in total were prepared (including dead volume) resulting in 55,000 iPSC-cardiac cells per Heart-Dyno. Harvested iPSC-cardiac cells were span down at 300 g for 3 min then resuspended in cold MEMα GlutaMAX (Thermo Fisher Scientific #32561037) with AA2P (200 µM), penicillin–streptomycin (1 %), B27 with insulin (4 %), FGF-2 (10 ng/ml), PDGF-B (10 ng/ml), and CHIR99021 (2 µM). After cell attachment to Heart-Dyno inserts, approximately 1 hr after seeding, 150 µl was added per well of the same media warmed in a 37 ° water bath. On day 17 and day 20, media was replaced with maturation media supplemented with aprotinin (33 µg/ml), FGF-2 (10 ng/ml) and PDGF-BB (10 ng/ml). On day 22 onwards, iPSC-cardiac organoids were maintained in weaning media with 1 nM recombinant insulin and aprotinin (33 µg/ml). On days 25 and 28, weaning media was supplemented with DY131 (3 µM) and MK8722 (10 µM).

### HiPSC-cardiac organoid RNA extraction

96 hr post-AAV transduction, organoids were manually removed from Heart-Dyno poles and placed in a 2 ml Eppendorf. 1 ml Trizol (Invitrogen #15596026) and a 5 mm stainless steel bead were added to tubes which were then vortexed for 30 seconds. After 5 min incubation at RT, the mixture was transferred to a fresh Eppendorf and frozen at –80 °C for a minimum of 12 hr. Samples were thawed on ice then acclimated to RT. 200 µl chloroform was added and tubes were shaken vigorously for 15 seconds then incubated at RT for 5 min. Samples were centrifuged at 12,000 g at 4 °C for 10 min. 400 µl output per sample was used for RNA extraction using the RNeasy Mini Kit (Qiagen #74004) according to the manufacturer’s protocol. Extracted RNA was treated using the RNase-Free DNase I set (Qiagen #79254) then measured by NanoDrop (Thermo Fisher Scientific).

### qPCR

RNA to cDNA conversion was performed using the SuperScript VILO cDNA Synthesis Kit (Thermo Fisher Scientific #11754050) according to the manufacturer’s protocol. Per 96-well plate well, 1 µL of TaqMan (Thermo Fisher Scientific) assay with probe (GAPDH, PGR or FKBP5) was added to 10 µL TaqMan Master Mix (2X) (Thermo Fisher Scientific #4444556), 2 µL cDNA and 7 µL nuclease-free water. Analysis was performed using the QuantStudio 5 Real-Time PCR System.

### siRNA and modRNA transfection

Day 15 hiPSC-cardiac monolayers were seeded in 384-well plates (12,500 cells per well) for immunofluorescence or in 12-well plates (1 million cells per well) following Matrigel-coating. Day 15 hiPSC-cardiac cells were matured in maturation media then weaning media using the directed differentiation protocol (Pocock et al., 2025). Transfection was performed on Day 28 in antibiotic-free weaning media using Opti-MEM (Thermo Fisher Scientific) and Lipofectamine RNAiMAX (Thermo Fisher Scientific) according to the manufacturer’s protocol. In 384-well plates, 0.6 µl RNAiMAX, 6 pmol siRNA and 62.5 ng modRNA was used per well. In 12-well plates, 15 µl RNAiMAX, 150 pmol siRNA, and 1562.5 ng modRNA was used per well. RNA was incubated with RNAiMAX for 30 min prior to addition to cells at a 1:1 ratio of transfection media to weaning media.

Cells were harvested for RNA-seq library prep or fixed for immunofluorescence after 48 hr transfection. PGR modRNA was purchased from VectorBuilder. Control modRNA was provided by Moderna.

### Bulk RNA-seq and analysis of hiPSC-cardiac monolayers transfected with modRNA and siRNA

RNA was extracted using the RNeasy Mini Kit (Qiagen #74004) according to the manufacturer’s protocol. Extracted RNA was treated using the RNase-Free DNase I set (Qiagen #79254) then measured by NanoDrop (Thermo Fisher Scientific).

Paired-end RNA-seq libraries were sequenced by AGRF. Per-lane FASTQ files were concatenated into a single file per sample. Read quality was assessed with FastQC (v0.12.1) then adapters and low quality bases were removed with Trim Galore (v0.6.6) using cutadapt. Reads were aligned to the human reference genome (Ensembl GRCh38, release 110 annotation) with STAR (v2.7.11b) with a splice-junction index from release 110 GTF and intron sizes limits 20 bp to 1 Mb. Alignments were indexed using samtools (v1.19.2) and counts were generated using featureCounts. Outputs were aggregated using MultiQC (v1.23).

Differential expression analysis was performed in R using DESeq2, with a significance threshold of padj < 0.01. PGR-regulated genes were obtained by comparing PGR modRNA with control modRNA transfected cells, both with non-targeting siRNA. PGR-regulated genes dependent on *BCL6*, *KLF15* or *ZBTB16* were obtained by an additional DESeq comparison between non-targeting siRNA with each gene target siRNA, both in the presence of PGR modRNA.

### Immunofluorescence

For immunofluorescence staining of 2D iPSC-cardiac monolayers, cells were fixed at a final concentration of 2.5 % paraformaldehyde (PFA) for 1 hr at RT, washed three times with PBS then permeabilised with 0.2 % TritonX-100/PBS for 30 min at RT and washed three times with PBS. Cells were blocked for at least 1 hr at RT or overnight at 4 °C with 2 % Bovine Serum Albumin (BSA, BovoStar) dissolved in PBS.

Primary antibodies were added in 2 % BSA/PBS overnight at 4 °C. After washing three times with PBS, secondary antibodies were added 1:500 with Hoechst 33342 (Thermo Fisher Scientific #H3570) 1:2000 in 2 % BSA/PBS for 1.5-2 hr at RT. Following three PBS washes, stained samples were maintained in PBS with sodium azide at 4 °C. Plates were acclimated to RT prior to imaging.

For immunofluorescence staining of 3D iPSC-cardiac organoids, cells were fixed with 30 µl 16 % PFA added on top of the existing 150 µl culture media (final concentration 2.67 % PFA) for 50 min at RT. Cells were washed with PBS three times consecutively then permeabilised with a PBS solution containing 0.25 % TritonX-100 and 5 % FBS. After a single PBS wash, blocking was performed with 2 % BSA/PBS with 5 % goat serum at 4 °C for at least 1 hr. Primary antibodies were diluted in 2% BSA/PBS and added overnight at 4 °C. Following two 1 hr PBS washes at 4 °C, secondary antibody was added in 2% BSA with Hoechst 33342 (1:1000). After three consecutive PBS washes, organoids were cleared using 60 % glycerol and 2.5 M fructose in dH_2_O for 30 min prior to imaging. Organoids were imaged in clearing solution.

### Microscopy and image analysis

2D iPSC-cardiac monolayers were imaged on the CellVoyager CV8000 High-Content Screening System (Yokogawa). Three z planes were imaged across 10 µm with five fields of view per well. Maximum intensity projections were automatically generated using the imaging software. Images were analysed using CellPathFinder (Yokogawa). Briefly, nuclei were segmented using the Hoechst channel, border nuclei were excluded, then mean and total intensity was measured per nucleus for all channels. Cells were assigned as cardiomyocytes by thresholding against staining for cardiac Troponin T (cTnT) or the alpha-actinin reporter where present.

iPSC-cardiac organoids were imaged on the Dragonfly 200 Spinning Disk Confocal Microscope (Andor) using a 20X air objective (NA 0.8, resolution 3.3 px/µm). Per organoid, three tiled fields with 10 % overlap were imaged with 9 z-slices over 200 µm. Fields were stitched together using Fusion software and exported as .ims files.

Images were processed using FIJI (ImageJ). .ims files were converted to .tiff format and maximum intensity projections for individual channels were generated. The ImageJ StarDist plugin was used to segment nuclei using the Hoechst channel. Image analysis was performed using CellProfiler using segmented nuclei as primary objects. Border nuclei were excluded and channel intensities were measured in the nuclear regions.

### Progesterone ligand dependence assay

12,500 hiPSC-cardiac cells (Day 15) were seeded per well in matrigel-coated 384-well PerkinElmer plates in RPMI-1640 + B27 with insulin with 10 µM ROCK inhibitor. The following day, media was replaced with RPMI-1640 + B27 with insulin without ROCK inhibitor. Two days after seeding, wells were assigned to and media changed with either standard medium (RPMI-1640 + B27 with insulin) or progesterone-free media, consisting of phenol red-free RPMI 1640 supplemented with 2 % B27 minus insulin minus progesterone, 1 % GlutaMax, 1% penicillin-streptomycin, 0.1 % AA2P, and additional insulin to a final concentration of 3.12 µg/ml. Subsequent media changes and treatments were performed in the assigned media.

Five days post-seeding, hiPSC-cardiac cells were transduced with AAV6-Halo-PGR or AAV6-Empty at an MOI of 1.21 x 10^5^ in 80 µl culture media. Two days post-transduction, culture media was aspirated and replenished with the same AAV6 +/− additional progesterone ligand (10 µM final concentration).

Two days after the second AAV6 transduction +/− progesterone, media was replaced with RPMI-1640 containing the HaloTag ligand diluted 1:1500 (2/3 manufacturer’s recommended concentration) and incubated for 1 hr at 37 °C. Cells were washed once with PBS then fixed in 2% PFA/PBS for 40 min at RT, then permeabilised with 0.2 % TritonX-100/PBS and stained for phospho-RB and cTnT.

### Bulk RNA-seq and analysis of hiPSC-cardiac organoids transduced with AAV6

RNA library preparation was carried out by Victorian Clinical Genetics Services (VCGS). Ribosomal RNA was depleted from total RNA using a Ribo-Zero Plus rRNA Depletion Kit (Illumina #20040526) before generating libraries using NEBNext Ultra II Directional RNA Library Prep Kit for Illumina (New England Biolabs #E7760S). RNA sequencing was carried out by VCGS. Libraries were sequenced at 40 million reads per sample with 2 x 150 bp sequencing on NovaSeq 6000.

Paired sequences were trimmed using Trimmomatic (v.0.39) then reads were aligned to the human genome (RefSeq hg38) using STAR aligner (v.2.7.10a). Transcript abundances were generated using RSEM (v1.3.3). Downstream analysis was performed using the *DESeq2* package in R (Love et al., 2014b). RSEM counts were rounded to integers and genes with < 10 counts summed across all samples were removed. Differential expression was modelled with the design ∼ Line + Treatment, using the hiPSC line (PB5.1 or PB10.5) as a covariate. Fold changes and p-values were computed by comparing samples transduced with AAV6-PGR versus AAV6-Empty (Wald test). Thresholds of padj < 0.01 and an absolute log_2_ fold change > 0.32 were used to categorise genes as significantly differentially expressed. Over-representation (ORA) analysis for Biological Processes (BP) was performed using the *ClusterProfiler* package using significantly differentially expressed genes for upregulated (log_2_ fold change > 0.32) and downregulated (log_2_ fold change < –0.32) genes independently.

#### RNA-seq comparison with human heart tissue

Sim et al., 2021 bulk RNA-seq gene sets were restricted to adult-like (‘AdultvsFetal_positive’) and fetal-like (AdultvsFetal_negative). Gene set enrichment analysis was performed in R using the package *fgsea* with default settings (nPermSimple = 100,000) with PGR-regulated genes ranked by log_2_FC (PGR compared to control) from DESeq2. For monolayers, PGR-regulated genes were determined using the thresholds padj < 0.01 and |log_2_FC| > 0.32 and for organoids, padj < 0.01 with no fold-change cutoff.

### CUT&RUN

After a total of 96 hr AAV transduction (refreshed midway at 48 hr), hiPSC-cardiac cells were harvested using Trypsin-EDTA and cryopreserved in 10 % DMSO/FBS. CUT&RUN was performed at the Advanced Genomic Services (AGRF Ltd. Australia) using the EpiCypher CUT&RUN platform following the manufacturer’s instructions. Briefly, 1×10^6 thawed cardiomyocytes were washed, counted, and immobilized on Concanavalin A–coated magnetic beads. Nuclei were permeabilized and incubated overnight at 4°C with the primary antibodies: anti-progesterone receptor (Cell Signaling Technology, D8Q2J, #8757), with H3K4me3 as a positive control and rabbit IgG as a negative control (EpiCypher, 13-0042 & 13-0060). Exogenous spike-in E. coli DNA was included to enable normalization across samples. pAG-MNase was then added, and chromatin digestion was initiated by calcium addition. Cleaved DNA fragments were released into the supernatant, purified, and quantified.

CUT&RUN libraries were prepared using the purified DNA fragments, which were end-paired, A-tailed and ligated to Illumina-compatible adapters. Libraries were PCR-amplified (15 cycles), purified and assessed for quality and fragment size distribution using an Agilent Bioanalyzer or TapeStation. Libraries were quantified using the Qubit dsDNA HS and qPCR assays and pooled in equimolar ratios and sequenced on an Illumina NovaSeq X Plus (AGRF Ltd) to generate paired-end 150bp reads.

Spike-in DNA was used to normalise read counts across samples, and peak calling thresholds were applied consistently to define high-confidence progesterone receptor binding sites.

### CUT&RUN analysis

CUT&RUN analysis was performed using the nf-core ‘cutandrun’ pipeline (Ewels et al., 2020; Hodgetts et al., 2026) for alignment, quality checks (*FastQC*), adapter trimming (*Trim Galore*), read alignment to the human reference genome (hg38) (*Bowtie 2*), filtering (*samtools*), peak calling (*SEACR*) and generation of bedGraph, bigWig and bedtools files. Tracks were visualised using bigWig files with the Integrative Genomics Viewer (IGV) (Robinson et al., 2011). HOMER software (*findmotifsgenome.pl*) was used to identify de novo motifs (200 bp either side of CUT&RUN peak summits) and instances of the PGR motif (400 bp either side of peak summits), in addition to annotating peaks with associated genes (*annotatePeaks.pl*).

Consensus peaks for AAV6-PGR and AAV6-Empty samples were generated. Peaks present in AAV6-Empty samples were filtered out from AAV6-PGR peaks, resulting in 10,767 regions linked to 6,951 genes by HOMER. Remaining peaks with a PGR motif were then filtered for (1,264 regions, 939 genes).

For comparison with publicly available datasets, Chromatin Immunoprecipitation (ChIP)-seq data was obtained from the supplementary data from Montague Redecke et al., 2025 (uterine endometrial stromal cells from T-HESC cell line); Dotts et al., 2023 (primary uterine myometrial cells), and Yin et al., 2012 (uterine leiomyoma primary benign tumour cells; breast cancer cells from T47D cell line).

## QUANTIFICATION AND STATISTICAL ANALYSIS

Data are presented as n = biological/experimental replicates, unless otherwise stated. Graphs were generated and statistical tests performed in R using the *ggplot2* and *rstatix* packages. Values of p < 0.05 were considered statistically significant. Benjamini-Hochberg adjustment was applied to all statistical tests between more than two groups. All statistical tests are two-tailed.

---

**Figure S1:**
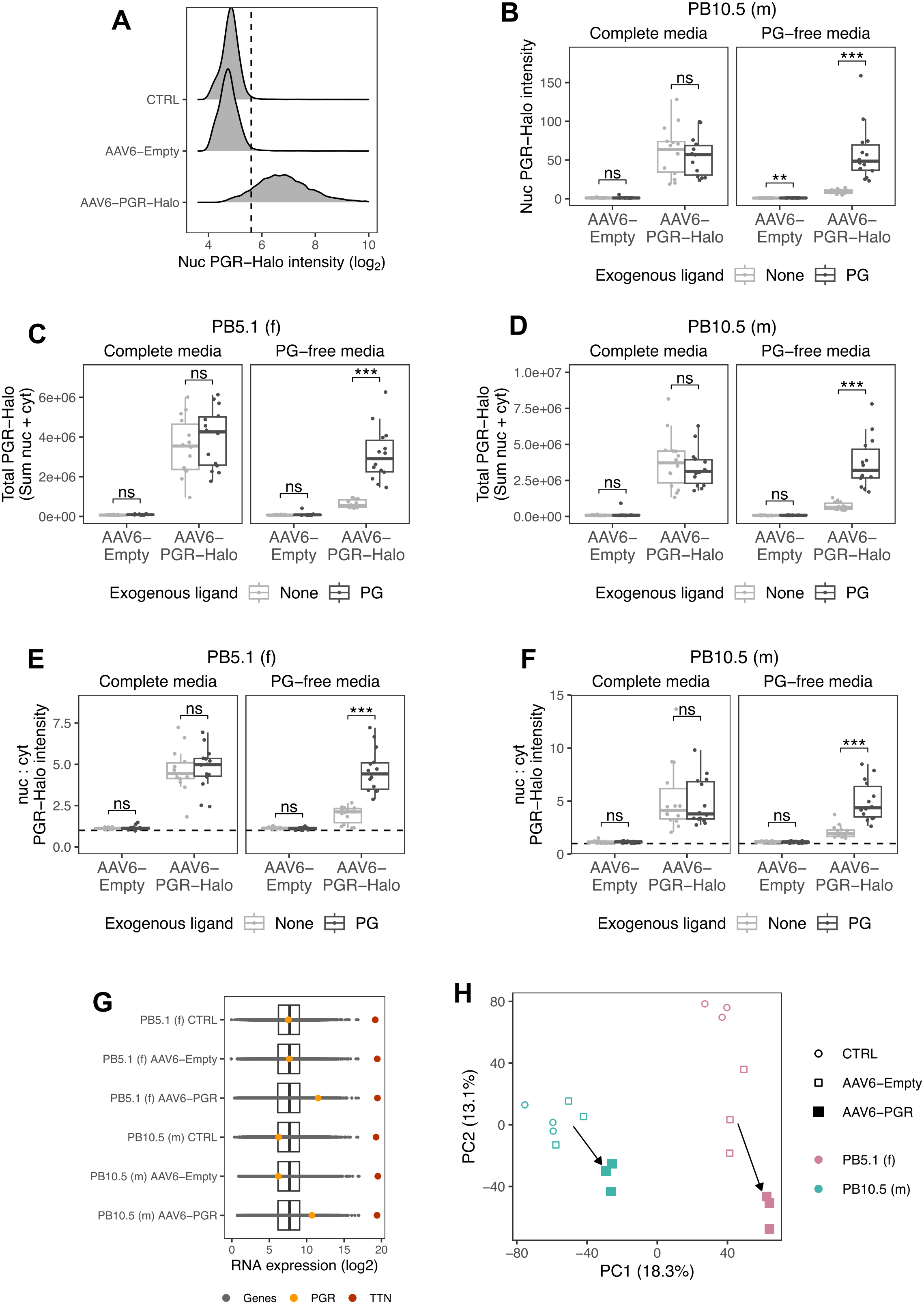
AAV6-PGR transduction increases total PGR and PGR nuclear translocation in a PG-ligand dependent manner. (A) Single cell measurement of mean nuclear PGR-Halo intensity using a fluorescent Halo ligand. HiPSC-cardiac monolayers were transduced for 96 hr with AAV6-PGR or AAV6-Empty (vector of comparable size) at MOI 1.21 x 105, or untransduced (CTRL). (B) Nuclear PGR-Halo intensity quantified using the Halo ligand in cardiac monolayers derived from PB10.5 (male) hiPSCs. Monolayers were transduced with AAV6-PGR-Halo or AAV6-Empty for 96 hr at MOI 1.21 x 105. Cardiac monolayers were maintained from day 15 to day 20 in complete media or progesterone (PG)-free media, with or without exogenous PG added (10 μM). Transduction was performed in the same PG conditions as maintenance. Points represent individual wells from 3 biological replicates. Boxplots show the median and interquartile range. Statistical tests were performed within each media and AAV condition, with PG addition compared to no exogenous PG ligand by two-sided Welch’s two sample t-test and Benjamini-Hochberg multiple test correction. NS: p > 0.05. ns (non-significant) = p > 0.05, * p < 0.05, ** p <0.01, *** p < 0.001. (C-D) Quantification of total PGR-Halo intensity using the total of the sum/integrated Halo intensity for the nuclear and perinuclear (cytoplasmic) regions for transduced cardiac monolayers derived from PB5.1 (female) and PB10.5 (male) hiPSCs. Monolayers were transduced for 96 hr at MOI 1.21 x 105 in complete media or media excluding the progesterone (PG) ligand, with or without exogenous PG (10 μM) addition, following 5 days maintenance in these conditions. Each point represents a technical replicate (well) for 3 biological replicates. Statistical tests were performed the same as in panel (B). (E-F) The ratio of nuclear to perinuclear (cytoplasmic) PGR-Halo intensity for transduced cardiac monolayers derived from PB5.1 (female) and PB10.5 (male) hiPSCs. Each point represents a technical replicate (well) for 3 biological replicates. The dashed horizontal line at y-intercept = 1 indicates equal signal in the nucleus and cytoplasm for comparison. Statistical tests were performed the same as in panel (B). (G) Gene expression using bulk RNA-seq in hiPSC-cardiac organoids from PB5.1 (female) or PB10.5 (male) hiPSC background treated with AAV6-Empty, AAV6-PGR, or vehicle control. Each point is an individual gene and represents the mean of three technical replicates. PGR (progesterone receptor) has been highlighted to show overexpression with AAV6-PGR. TTN, encoding the sarcomeric and largest protein Titin, has also been highlighted due to its significantly higher abundance relative to other genes detected. (H) Principal component analysis for mRNA abundance assayed by RNA-seq in hiPSC-cardiac organoids transduced for 96 hr with AAV6-PGR or AAV6-Empty (vector of comparable size) at MOI 1.21 x 105, or untransduced (CTRL). Pink = cardiac organoids from PB5.1 (female) hiPSCs. Turquoise = cardiac organoids from PB10.5 (male) hiPSCs.

**Figure S2:**
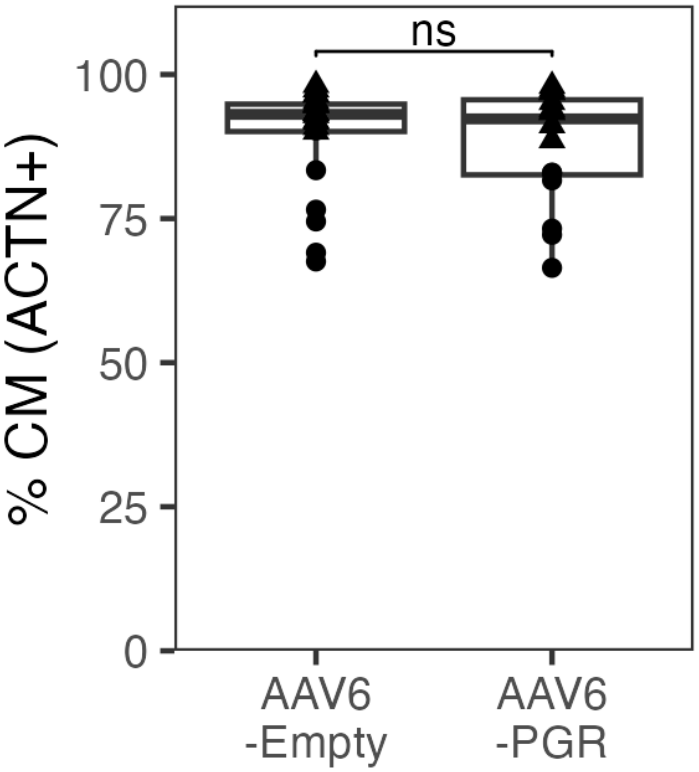
AAV6-PGR expression does not affect cardiomyocyte viability Quantification of the percentage of hiPSC-cardiac cells positive for ACTN2 indicating no effect of PGR expression on the relative proportion of cardiomyocytes. Data are shown for technical replicates (wells) from 3 biological repeats (indicated by shape).

**Figure S3:**
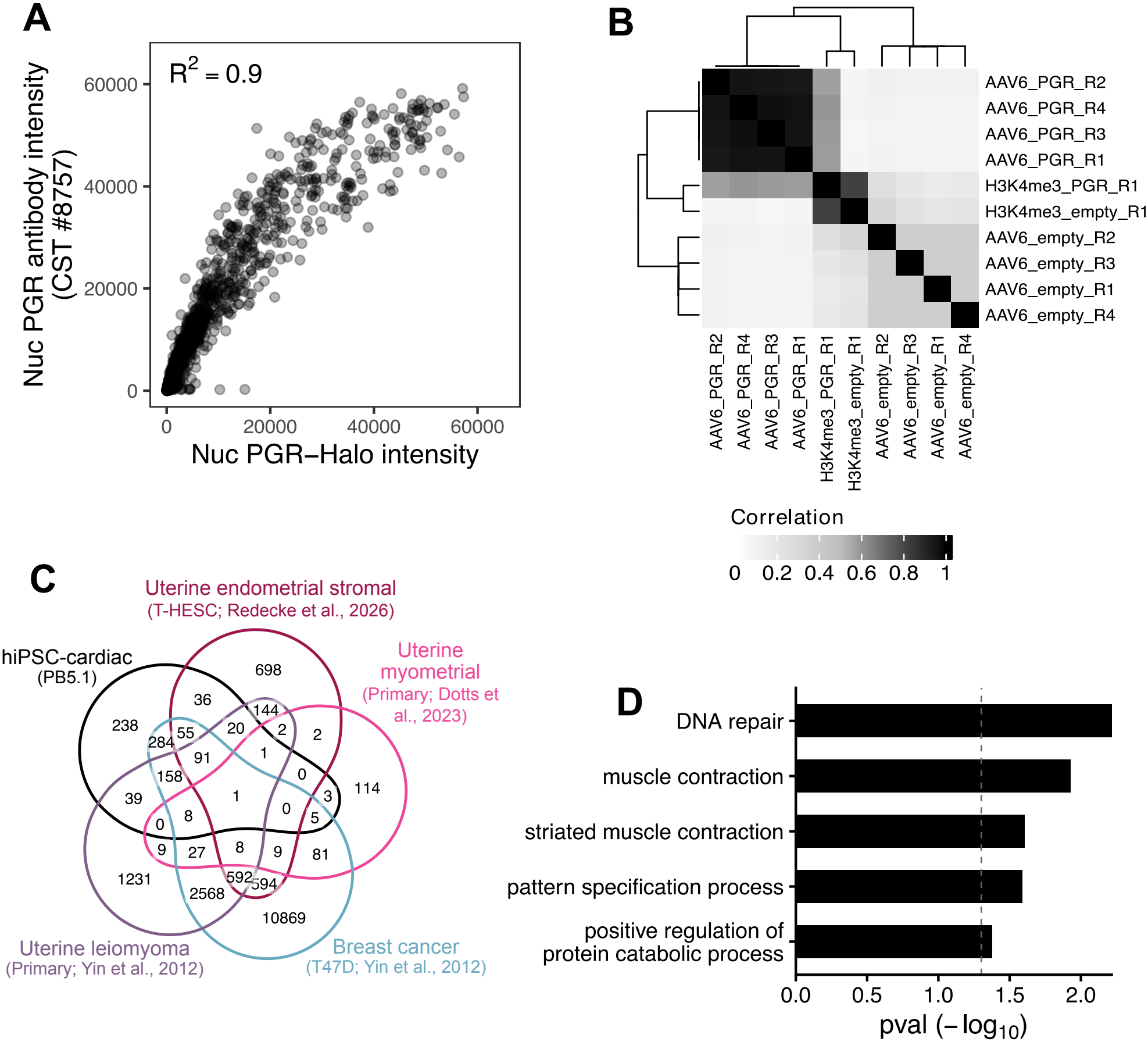
QC and gene set enrichment for PGR CUT&RUN in hiPSC-cardiac cells. (A) Single cell quantification and correlation (R2 = 0.9) of nuclear PGR antibody intensity (Cell Signalling Technology #8757) and nuclear PGR-Halo intensity with Halo ligand in AAV6-PGR transduced hiPSC-cardiac monolayers (96 hr MOI 1.21 x 105). (B) Correlation between CUT&RUN signal at peaks detected for hiPSC-cardiac cells transduced with AAV6-PGR or AAV6-empty. Samples were probed with anti-PGR or anti-H3K4me3 as a quality control. (C) Detailed overlap of PGR-bound regions in this study (CUT&RUN; 939 genes) compared to four published datasets (ChIP-seq) assessing breast cancer cells (15349) and three types of uterine cells: endometrial stromal (3069 genes), leiomyoma (4898 genes) and myometrial (270 genes). (D) Top 5 pathways according to raw p-value identified by over-representation (ORA) analysis for Biological Processes (BP) using the 238 hiPSC-cardiac specific PGR-bound genes. No pathway was statistically significant with adjusted p-value (Benjamini-Hochberg).

**Figure S4:**
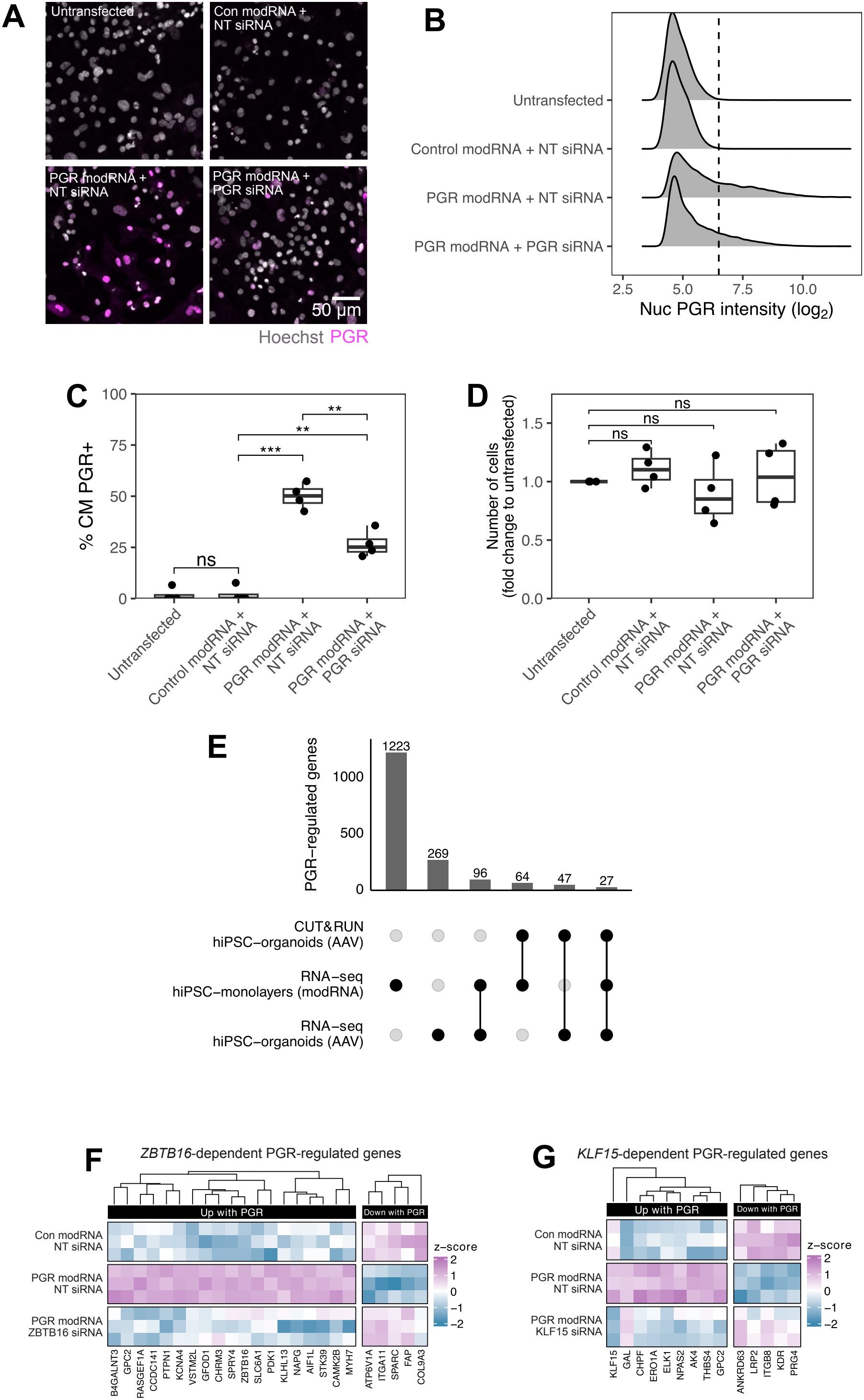
modRNA and siRNA regulation of PGR expression in hiPSC-cardiac cells. (A) Representative images of PGR and Hoechst staining in hiPSC-cardiac cells (PB5.1) transfected for 48 hr with control or PGR modRNA, simultaneous with non-targeting (NT) or PGR siRNA for gene knockdown. Untransfected cells were treated with Optimem without any transfection reagents. (B) Single cell quantification of nuclear PGR antibody intensity in transfection conditions from (A). A threshold at y-intercept = 7 was used to categorise cells as PGR-positive. (C-D) Percentage of cardiomyocytes (cTnT+ cells) positive for PGR and number of cells per modRNA/siRNA condition. Each point represents a biological replicate (n = 4) that is the mean of at least 4 technical replicates. (E) Upset plot showing overlap of PGR-regulated genes or genes associated with PGR-bound genomic regions identified by 1) CUT&RUN analysis of genomic regions containing a PGR motif for hiPSC-cardiac monolayers transduced with AAV6-PGR; 2) RNA-seq analysis of differentially expressed genes for hiPSC-cardiac monolayers transfected with PGR modRNA; RNA-seq analysis of differentially expressed genes for hiPSC-cardiac organoids transduced with AAV6-PGR. (F-G) RNA-seq quantification of mRNA abundance of ZBTB16 and KLF15-dependent PGR-regulated genes for hiPSC-cardiac monolayers transfected with control modRNA with non-targeting (NT) siRNA, PGR modRNA with NT siRNA, or PGR modRNA with siRNA against ZBTB16 or KLF15. Data are shown for three biological repeats per condition and z-score normalised per gene.

